# Endometrial tissue cues and transforming growth factor β1 cooperatively reprogram memory T cell landscape in endometriosis under γδ T cell regulation

**DOI:** 10.64898/2026.12.09.772658

**Authors:** Dan Hoang Nguyet Vo, Kasthuri Ravishanker, Katherine B Zutautas, Patricia D A Lima, Alexandra Wodz, Kartik Sachdeva, Michael Apostolides, Minqi Xu, Timothy Childs, Bruce A Lessey, Chandrakant Tayade

## Abstract

Endometriosis (EM) is characterized by persistent immune dysfunction and inflammation. However, whether the peritoneal and ectopic lesion microenvironment in EM shapes the tissue-adapted T cell memory repertoire remains to be elucidated. In this study, we utilized EM and non-EM control samples, a publicly available single-cell RNA sequencing (scRNAseq) dataset, an EM-induced mouse model with transforming growth factor β1 and endometrial fragments exposure to gain insights into the mechanisms underlying local T cell recruitment, differentiation and tissue residency. We observed a significant enrichment of tissue resident memory T cells (T_RM_) within the ectopic EM lesions in patients compared to their eutopic endometrium and normal endometrium from non-EM individuals. Moreover, we found that transcriptionally distinct clusters of activated T_RM_-like CD4^+^ and gamma delta (γδ) T cells were associated with EM. In EM mice, TGF-β1 and endometrial tissue cues in combination promoted γδ and CD4^+^ T_RM_ accumulation in EM lesions. Finally, blockade of TCRγδ in γδ T cells altered the peritoneal immune environment and T_RM_ subpopulation within the EM lesion. Altogether, these findings reveal the heterogeneity, transcriptional programs and development of tissue adapted memory T cells in EM in response to EM-associated stimuli.

## INTRODUCTION

Endometriosis (EM) is a chronic inflammatory condition in which immune dysfunction facilitates lesion survival outside the uterus after endometrial fragments (EF) relocation through retrograde menstruation. However, it remains unclear whether the adaptive immune system develops immunological memory to misplaced EF and local inflammatory milieu, thereby perpetuating disease progression and contributing to lesion persistence. Migration and positioning of innate and adaptive immune cells, including memory T cells (Tmem) within tissues, are essential to the rapid immune response and chronic persistence of diseases. Upon activation, Tmem are equipped to enter peripheral tissues via chemokine receptors and their ligands[1, 2]. While central memory T cells (T_CM_) and effector memory T cells (T_EM_) circulate through secondary lymphoid organs and peripheral tissues, tissue-resident memory T cells (T_RM_) identified by classic surface markers of CD69, CD103, or CD49a permanently remain within tissues[3]. Establishment of T_RM_ relies on transforming growth factor β1 (TGF-β1) as a central signal for residency program in physiological tissues and inflammatory sites[4–6]. In EM, TGF-β1 signaling has emerged as a central pathological pathway by enhancing angiogenesis, fibrosis and cell invasion[7–12]. Although few studies reported alterations in Tmem populations between EM patients and healthy controls, conclusions have not been drawn yet[13–16]. Therefore, whether Tmem and their subsets, particularly T_RM_ are regulated in EM remains poorly understood. A major knowledge gap still revolves around the influence of TGF-β1 on T_RM_ establishment in EM lesions.

Here, we used quantitative RT-PCR, multiplex immunofluorescence (mIF) staining and analysis of public scRNAseq dataset to assess the enrichment of T_RM_ within EM lesion. In addition, we mechanistically investigated the influence of TGF-β1 and EF as tissue signal cues on Tmem expansion and how it influences the EM lesion microenvironment. Finally, we discovered a central role of gamma delta (γδ) T cells in T_RM_ expansion by blocking TCRγδ. Our findings identify T_RM_ as a previously underappreciated component of the EM lesion microenvironment. Most importantly, γδ T cells emerge as a key regulator of the peritoneal immune state in response to TGF-β1 and recurrent EF exposure, facilitating the seeding of γδ and CD4^+^ T_RM_ cells within EM lesions. This study provides a mechanistic framework linking the establishment of a T_RM_ response in EM.

## RESULTS

### EM lesions were enriched with T_RM_

T_RM_ cells are identified by the expression of CD69 and CD103 through several parabiosis and transplantation studies in mouse and human[17–19]. In EM, ectopic lesions, particularly deep infiltrating EM, exhibit dense α-SMA^+^ activated myofibroblasts and smooth muscle cells contributing to fibrosis and tissue remodeling[20–22]. To assess T_RM_ number and localization within the ectopic lesions, we conducted mIF staining for CD3, CD69, CD103 and α-SMA on two tissue-microarrays (TMA) constructed from EM lesions (“ectopic”) and endometrium tissues (“eutopic”) of EM patients and endometrium tissues (“normal”) of healthy donors. Proliferative and secretory phases were considered to account for potential menstrual cycle-related on T_RM_ differences. CD69 was co-expressed with CD103 and highly enriched on T cells in ectopic lesions compared to normal and eutopic endometrium (Fig. 1a). We found that CD3^+^ CD69^+^ CD103^+^ T_RM_ was significantly enriched in ectopic lesions, particularly in secretory phase compared to the eutopic and normal endometrium (Fig. 1b,c). CD3^+^ CD69^+^ CD103^+^ T_RM_ seemingly localized in the stromal region rich in α-SMA in ectopic lesions (Fig. 1a). Therefore, we questioned whether tissue regions enriched with T_RM_ cells tend to have greater α-SMA^+^ area. We found the number of CD3^+^ CD69^+^ CD103^+^ T_RM_ cells was positively associated with α-SMA^+^ density across TMA cores of ectopic lesions in both proliferative and secretory phases (Fig. 1d,e). These data demonstrate a spatial association between T_RM_ accumulation and pro-fibrotic areas within EM lesions.

**Fig. 1:**
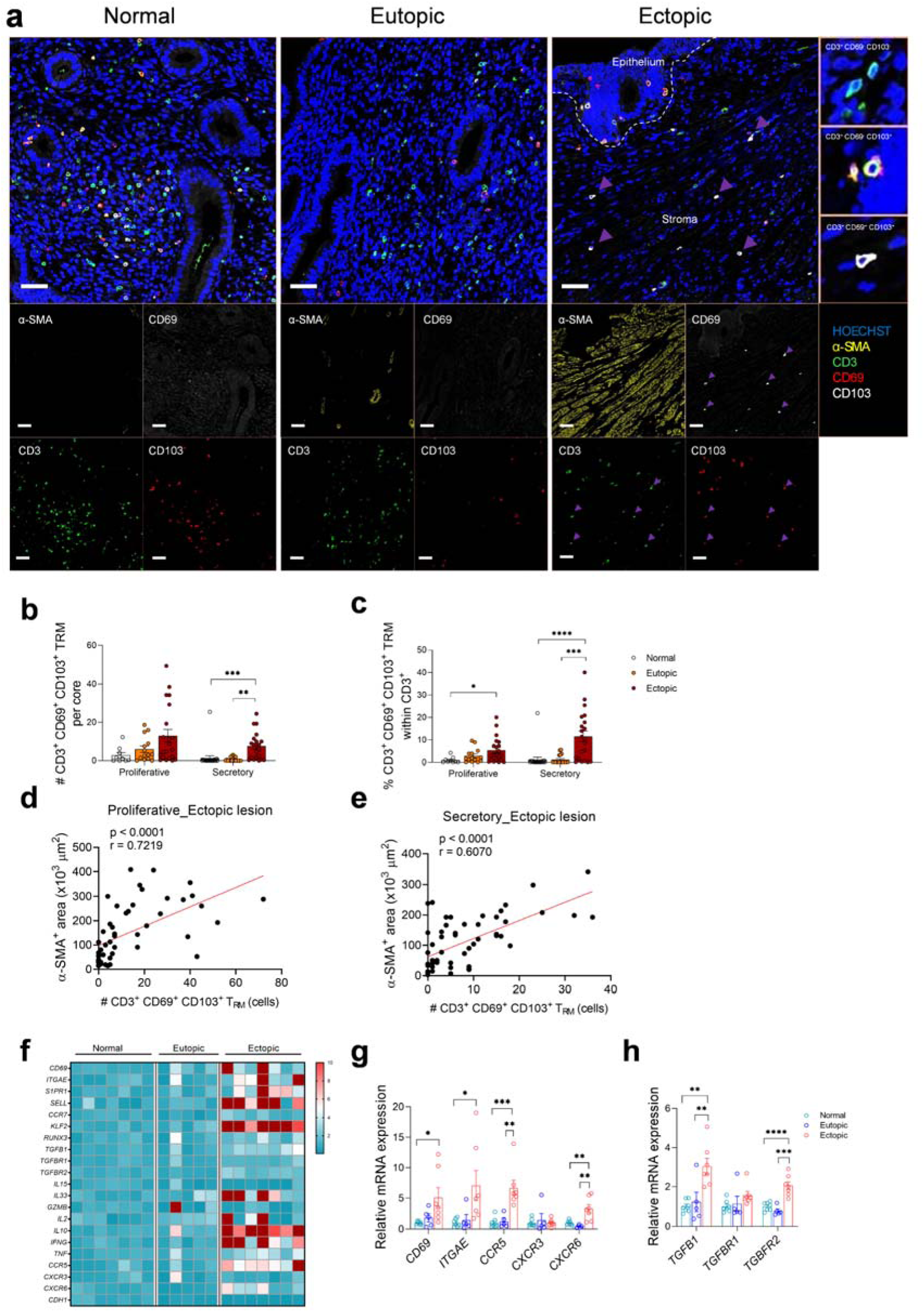
T_RM_ are enriched in ectopic lesions of EM patients. (a) Representative image of mIF staining for nuclei (blue), CD3 (green), CD69 (white), CD103 (red) and α-SMA (yellow) on TMA from ectopic lesions (“ectopic”) and eutopic endometrium (“eutopic”) from patients and normal endometrium (“normal”) from non-EM individuals. Arrow heads (purple) indicate CD3^+^ CD69^+^ CD103^+^ T_RM_. Scale bar = 50 μm. (b,c) Quantification of (b) cell number and (c) proportion CD3^+^ CD69^+^ CD103^+^ T_RM_ within CD3^+^ T cells per core at proliferative stage (normal n=9, eutopic n=14, ectopic n=21) and secretory stage (normal n=21, eutopic n=18, ectopic n=21). Each data point represents the average value of the three TMA cores from one patient. Data were expressed as mean ± SEM and were analyzed by one-way ANOVA and Tukey’s multiple comparisons test, *p<0.05, **p<0.01, ***p<0.001, ****p<0.0001. (d,e) Scatter plot showing the relationship between the absolute number of CD3^+^ CD69^+^ CD103^+^ T_RM_ and the area of α-SMA^+^ expression across individual TMA cores of ectopic lesions from patients at (d) proliferation stage (n=49) and (e) secretory stage (n=57). Each dot represents one TMA core. Non-parametric Spearman’s correlation test was used to determine r and p value. (f) Heat map representing targeted RT-qPCR analysis of selected genes encompassing tissue homing and exit markers, T_RM_-associated cytokines, chemokines and transcription factors in ectopic lesions (n=7) and eutopic endometrium (n=5) from EM patients and normal endometrium (n=7) from non-EM individuals. (g) Bar graph showing the mRNA levels of tissue retention markers (*CD69, ITGAE*) and chemokine receptors in T_RM_ (*CCR5, CXCR3, CXCR6*). (h) mRNA levels of TGFB1 and its receptors *TGFBR1* and *TGFBR2* genes. Data were expressed as mean ± SEM and were analyzed by one-way ANOVA and Tukey’s multiple comparisons test, *p<0.05, **p<0.01, ***p<0.001, ****p<0.0001.

Next, we analyzed T_RM_-associated gene signatures in total RNA from an independent patient cohort to validate the mIF findings. We found significantly higher gene expression levels for multiple genes associated with T_RM_ in ectopic lesions compared to normal and eutopic endometrium (Fig. 1f). Tissue retention markers (*CD69, ITGAE*) and chemokine receptors (*CXCR6, CCR5*) were significantly increased in the EM lesions compared to eutopic and normal endometrium (Fig. 1g), consistent with a T_RM_-associated resident transcriptional profile. Ectopic EM lesions also exhibited significantly higher transcript levels of T cell trafficking molecules including *CCR7, SELL, S1PR1,* and *KLF2* (Supplementary Fig. 1a) relative to eutopic and normal endometrium, suggesting coexistence of resident and recirculating transcriptional programs, potentially reflecting cellular heterogeneity. Gene expression of *RUNX3* and *IL15,* which have been implicated in T_RM_ differentiation in barrier tissues, was not significantly altered (Supplementary Fig. 1a). Expression of *TGFB1* and *TGFBR2* encoding TGFβ Receptor II, were significantly upregulated in EM lesions (Fig. 1h), consistent with potential activation of TGF-β1 pathway linked to T_RM_ establishment. *IL-33*, implicated in enhancing CD69 and T_RM_ response magnitude[23, 24], was also increased in EM lesions (Supplementary Fig. 1a). Thus, our data indicates that the microenvironment of ectopic EM lesion supports T_RM_ expansion.

### Activated CD4 T cells with T_RM_-associated transcriptional features increased in EM

To further validate our findings, we analyzed public dataset GSE213216 from Fonseca et al., 2023[25] (see “Methods”). We isolated T/NK cells cluster (101,217 cells) from their dataset and identified 19 T cell clusters (72,592 cells) (Fig. 2a). Among them, nine clusters were *CD4*^+^ and eight clusters were cytotoxic *NKG7*^+^ *CD8A*^+^ (Fig. 2b). *CCR7* was expressed by *CD4*^+^ clusters (c6 and c13) while *ITGAE* was uniformly expressed across all clusters (Fig. 2b), indicating that although *ITGAE* expression was not uniquely expressed by CD8 T cells, the ability to recirculate lymphoid organs from the endometrium was mostly reserved to CD4 T cells. Next, we characterized the transcriptional profile of the clusters using top 3 differentially expressed genes (DEG), lineage-defining genes and functional markers of major Tmem subsets (Fig. 2c,d). We excluded c15 and c18 having NK cell identity with low expression of TCR complex (*CD3D, CD3E, CD3G*), *CD4* and *CD8A* and predominant expression of NK-associated genes (*NKG7, PRF1, FCER1G, TYROBP*) from the downstream analysis (Fig. 2d). Although several clusters exhibited differences depending on the tissue types (Fig. 2e), we performed statistical comparison at patient level. We found the proportion of c2 was significantly increased in EM compared to eutopic endometrium (Fig. 2f). c17 showed a reduction in EM compared to eutopic endometrium although the difference did not reach statistical significance (*p=0.053*) (Fig. 2f).

**Fig. 2:**
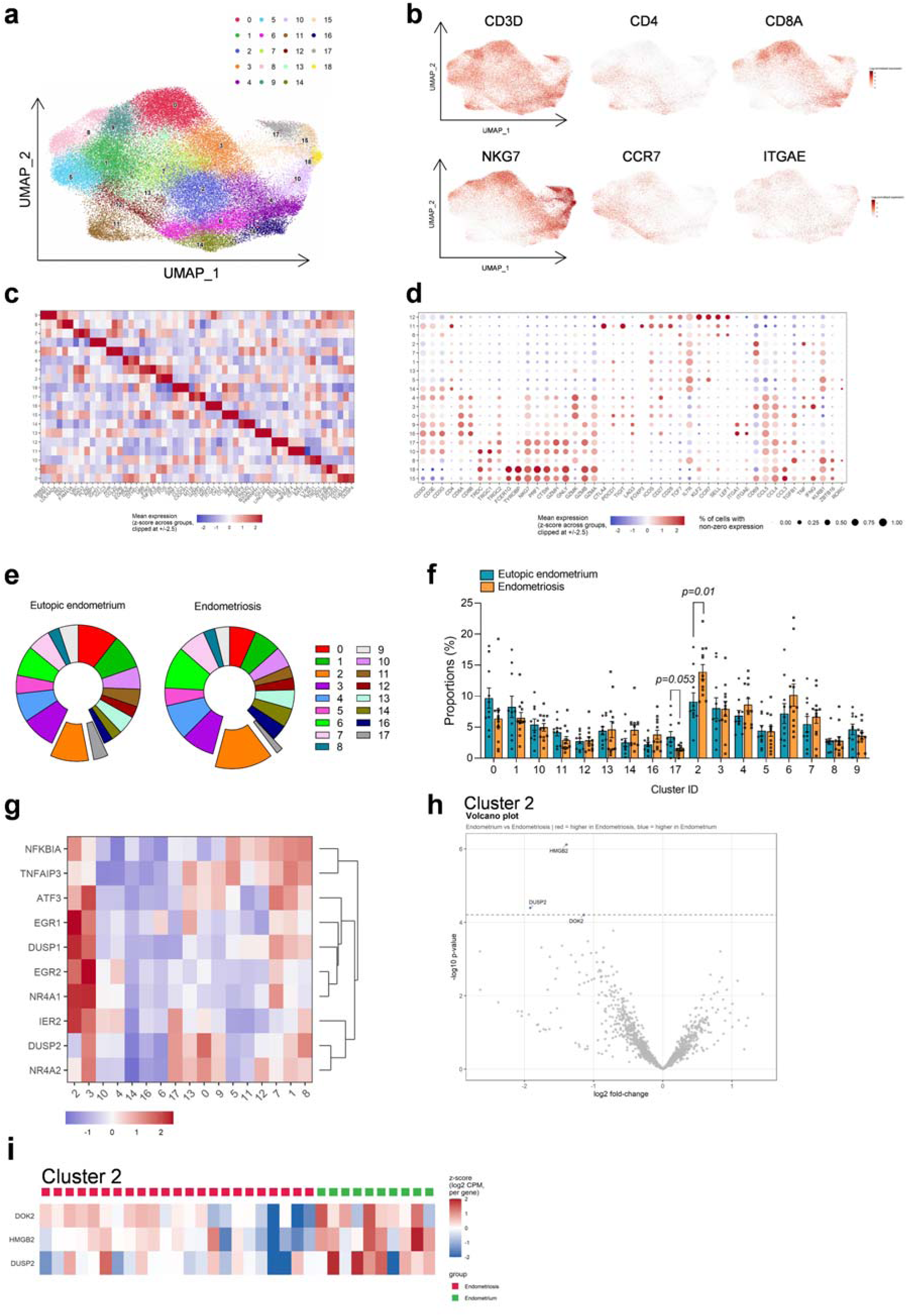
T cell heterogeneity associated with EM. (a) UMAP representation depicting 19 clusters of total 72,592 *CD3D*^+^ cells from 49 samples of the original dataset. (b) Feature UMAP plots for T cell-lineage markers, NK and cytotoxic marker, tissue exit and tissue homing marker. (c) Heatmap showing the top three differentially expressed genes across clusters. (d) Dot plot showing the expression of selected genes for cell type identification. (e) Pie chart showing the cluster proportions in eutopic endometrium and EM. (f) Bar graph showing cluster proportions in eutopic endometrium and EM at patient level. Each data point represents one patient or healthy individual (“Endometriosis” n=12, “Eutopic endometrium” n=10). No data point from the dataset was excluded. Data were expressed as mean ± SEM and analyzed by unpaired two-tailed Student’s t test. (g) Heatmap showing selected genes associated with inflammatory response. (h) Volcano plot showing the pairwise DEGs between cluster 2 of eutopic endometrium and EM. Blue dots represent downregulated genes in cluster 2 of EM samples. (e) Heatmap showing the three DEGs in cluster 2 across samples.

In recent studies, upregulated expression of Activator Protein 1 (AP-1) complex members has been heavily implicated in tissue resident memory differentiation and recall potential of T cells [26, 27]. AP-1 complex components (*FOS, FOSB*, *JUN*) were strongly expressed in c2 (Fig 2c). c2 also highly expressed *IL7R*, *CD69, CCL5* and *KLRB1* levels and lowly expressed *CCR7* and *SELL* (Fig 2d), indicating a tissue-adapted memory state. These data suggest c2 adopts a T_RM_-like transcriptional program. Among T cells, c2 cells were the most abundant in EM tissues (Fig. 2e). These cells showed strong expression of several genes encoded for activators and regulators of inflammatory signaling including MAPK signaling factor (*DUSP1*), NF-κB negative regulators (*NFKBIA, TNFAI3*), nuclear receptor involved immune activation (*NR4A1*) and immediate-early response genes (*EGR1, EGR2, IER2*) (Fig. 2g), suggesting activated or recently stimulated state rather than a resting state. We then performed a pseudo bulk DEG analysis on c2 from eutopic endometrium and EM samples. We observed downregulated expressions of inflammatory brakes *DOK2* and *DUSP2* and chromatin-binding protein *HMGB2* in EM compared to eutopic endometrium (Fig 2h,i), suggesting reduced intrinsic negative regulation of MAPK/ERK cascade and proliferation that favored chronic activation of c2 cluster in EM. These data indicate that T_RM_-like CD4 T cells in EM transition into a highly activated state compared to their endometrium counterpart.

### Rechallenge of EF did not alter Tmem landscape of EM mice

To better understand how the peritoneal environment regulates Tmem and promotes T_RM_ establishment in EM lesions, we first investigated a repeated antigen exposure model in EM mice. In infectious diseases, the formation and expansion of Tmem mostly rely on repeated antigenic exposure to provide faster and stronger protection than the initial exposure to clear the pathogens[28]. In autoimmune diseases, persistent self-antigen can sustain autoreactive Tmem, and T_EM_ are thought to be key drivers of disease persistence[29, 30]. To mimic retrograde menstruation where EF are relocated into the peritoneal cavity in human, we repeatedly injected EF from donor mice to recipient EM mice (see “Methods”, Fig. 3a and Supplementary Fig. 2a). Memory T cell subsets were classified based on surface CD44 and CD62L expression of γδ, CD4^+^ and CD8^+^ T cells (Supplementary Fig. 2b). Following EF rechallenge, the total numbers of recovered cells and CD3^+^ T cells in the peritoneal fluid (PF) were significantly reduced in EM+EF group compared to Sham control group (Fig. 3b,c). Within total CD3^+^ T cells, peritoneal CD4^+^ and CD8^+^ T cell proportions were unchanged (Fig. 3d). We found a significant increase in CD4^+^ T_CM_ proportion in Sham+EF, EM and EM+EF groups compared to Sham control (Fig. 3g). T_EM_ populations remained unchanged across all T cell subsets (Fig. 3e-h). CD4^+^ and CD8^+^ effector T cell (T_E_) populations were significantly reduced in groups challenged with EF compared to PBS group (Fig. 3g,h). In the spleen, there were no substantial changes in major T cell subsets; however, CD4^+^ T_E_ and CD8^+^ T_EM_ was reduced in EM+EF group (Supplementary Fig. 2c-i). A previous study demonstrated that peritoneal CD3^+^ T cells have elevated CD69 expression in EM patients[31]. We found that rechallenging EM mice with EF did not upregulate the frequencies of CD69^+^ T cells (Fig. 3i,j and Supplementary Fig. 2h); however, the proportion of peritoneal CD103^+^ γδ T cells significantly increased with repeated EF exposure, which was not observed in the spleen (Fig. 3k,l and Supplementary Fig 2i). Overall, repeated EF exposure did not substantially alter Tmem composition but elicited CD103 expression in γδ T cells.

**Fig 3:**
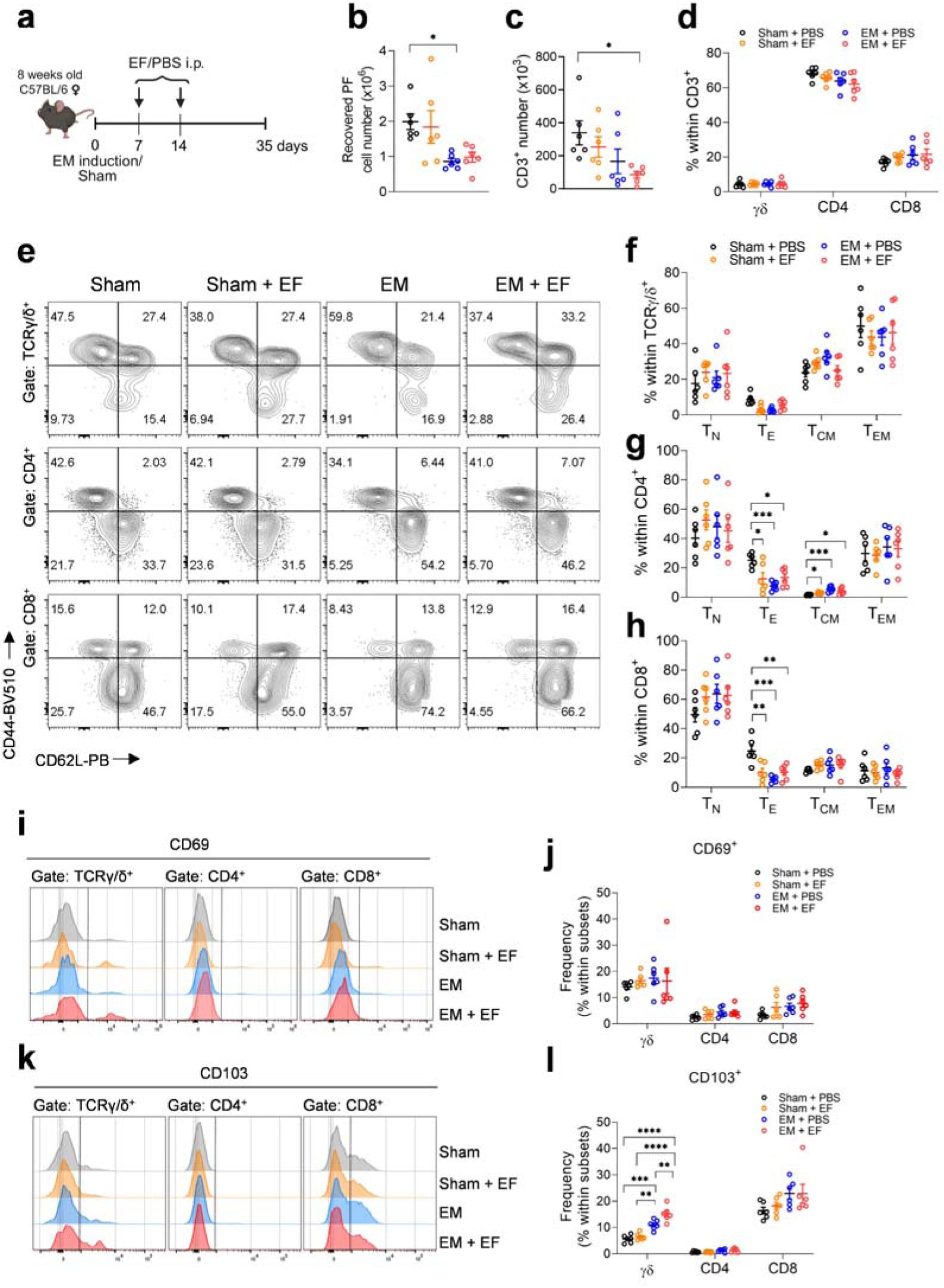
EF rechallenge is insufficient to induce memory T cells alteration in EM mice. **(a)** Schematic diagram of EF rechallenges in mice undergoing Sham surgery or EM induction **(b)** Bar plot showing cell number and **(c)** absolute total number of CD3^+^ T cells recovered from peritoneal lavage. **(d)** Bar plot showing the frequency of γδ, CD4^+^ and CD8^+^ T cells expressed as percentage within CD3^+^ population. **(e)** Representative flow cytometry plots showing the gating of naïve T cells T_N_ (CD44^lo^ CD62L^+^), effector T cells T_E_ (CD44^lo^ CD62L^-^), central memory T cells T_CM_ (CD44^hi^ CD62L^+^), effector memory T cells T_EM_ (CD44^hi^ CD62L^-^). **(f-h)** Statistical summary of γδ T_N_, T_E_, T_CM_, T_EM_ percentage within their parent **(f)** γδ T cell, **(g)** CD4^+^ and **(h)** CD8^+^ T cell populations. **(i)** Histogram showing the distribution of CD69 expression gated directly from γδ T cell, CD4^+^ and CD8^+^ T cell. **(j)** Bar plot showing the statistical quantification of CD69^+^ percentage within γδ T cell, CD4^+^ and CD8^+^ T cell populations. **(k)** Histogram showing CD103 expressing-γδ, CD4^+^ and CD8^+^ T cell populations. **(l)** Quantification of CD103^+^ populations expressed as percentage within γδ T cell, CD4^+^ and CD8^+^ T cell populations. Data were expressed as mean ± SEM and were analyzed by one-way ANOVA and Tukey’s multiple comparisons test, n=6 *p<0.05, **p<0.01, ***p<0.001, ****p<0.0001.

### EF and TGF-β1 in combination expanded migratory activated T_EM_ in EM mice

Given that repeated EF exposure had modest impact on the peritoneal Tmem landscape, we examined whether local TGF-β1 signal influence Tmem populations. We first assessed TGF-β1 receptor II (TGFβRII) on T cells in untreated mice (Supplementary Fig. 3a). The proportions of TGF-βRII^+^ γδ and CD4^+^ T cells were significantly higher than TGFβRII^+^ CD8^+^ T cells in peritoneal cavity but not in the spleen while CD8^+^ T cells showed notably higher receptor density on their surface, as indicated by an increase in the TGFβRII median fluorescence intensity (MdFI) (Supplementary Fig. 3b,c). Within each T cell subset, the peritoneal T_CM_ and T_EM_ showed significantly higher TGFβRII^+^ proportions and MdFI compared to their naïve and effector counterparts (Supplementary Fig. 3d,e). However, this difference was not observed in splenic T cells (Supplementary Fig. 3f,g). Naïve mice treated with TGF-β1 exhibited significantly increased T_EM_ proportions across γδ, CD4^+^ and CD8^+^ T cell subsets, accompanied by a reduction in naïve T cells (Supplementary Fig. 4a-g). In spleen, TGF-β1 showed modest effect on Tmem (Supplementary Fig. 4l-p). In PF and spleen, γδ T cells were highly responsive to TGF-β1 in upregulating CD69 and CD103, compared to CD4^+^ and CD8^+^ T cells (Supplementary Fig 4h-k and Supplementary Fig. 4q,r). Overall, our data showed that TGF-β1 elicited a local peritoneum-specific effect on T cell differentiation, promoting T_EM_ phenotype while inducing CD103 expression on γδ T cells.

Next, we determined the effect of TGF-β1 alone and in combination with repeated EF exposure in EM mice (Fig. 4a). TGF-β1 and TGF-β1+EF groups reduced the number of cells recovered from the peritoneal lavage but increased the abundance of total T cells in EM mice (Fig. 4b-d). The relative proportions of γδ, CD4^+^ and CD8^+^ T cell subsets within CD3^+^ T cells remained largely unchanged while γδ and CD4^+^ T cells particularly increased in absolute numbers (Fig 4e-g). We further examined the memory subpopulations and found that γδ and CD4^+^ T_EM_ cells in EM mice were preferentially responsive to TGF-β1, as TGF-β1 and TGF-β1+EF expanded γδ T_EM_ compared to PBS control and CD4^+^ T_EM_ compared to both PBS and EF groups, while CD8^+^ T_EM_ remained unchanged (Fig. 4h-k). While the proportions of T_EM_ within γδ and CD4^+^ T cells were unaltered across treatments, TGF-β1+EF selectively upregulated CD69 in γδ and CD4^+^ T_EM_ compared to PBS and EF groups, while the CD103^+^ T_EM_ remained unchanged (Supplementary Fig. 5f-i). Splenic T cells were not affected by the treatments in the same manner (Supplementary Fig. 5a-e). These data indicate that TGF-β1 selectively supports the expansion of peritoneal CD69^+^ γδ and CD4 T_EM_ in EM mice.

**Fig. 4:**
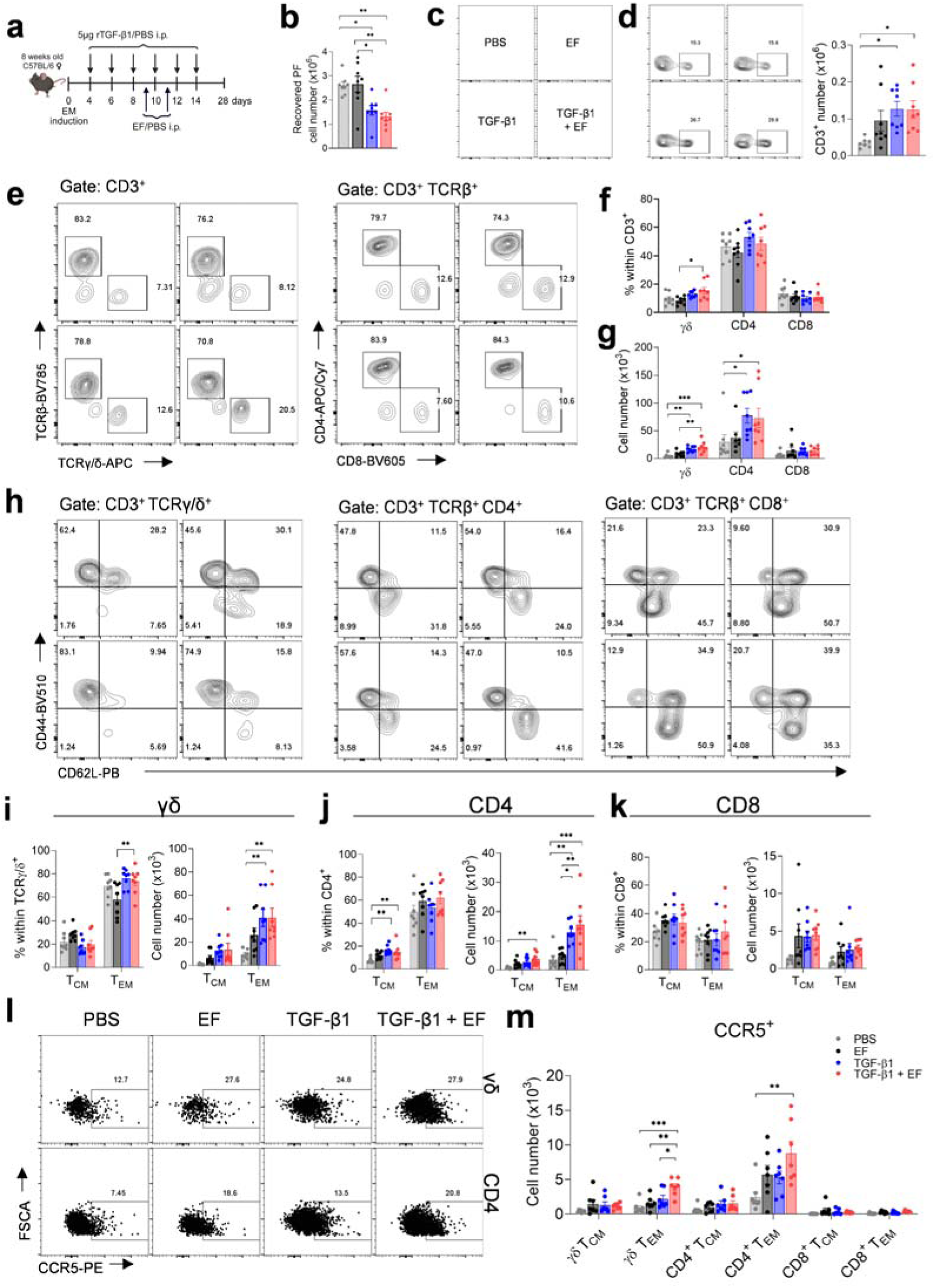
TGF-β1 and EF in combination induce CCR5^+^ γδ and CD4 T_EM_. **(a)** Schematic diagram showing EM induction performed on 8 weeks old female C57BL/6 mice which were then treated with 100µL of PBS or recombinant TGF-β1 (5µg/mice) once every two days for 6 times. After the third administration, mice received 200µL PBS or EF twice every other day. Flow cytometry analysis was conducted on the collected peritoneal cells. **(b)** Total cell number in PF lavage. **(c)** Visual panel showing the four treatment labels (PBS, EF, TGF-β1 and TGF-β1+EF). **(d)** Total number of peritoneal CD3^+^ T cells. **(e)** Representative plots showing the gating of γδ, CD4^+^ and CD8^+^ T cells. **(f)** Frequency and **(g)** total number of γδ, CD4^+^ and CD8^+^ T cells within CD3^+^ population. **(h)** Flow plots showing T_CM_ (CD44^hi^ CD62L^+^) and T_EM_ (CD44^hi^ CD62L^-^) populations within γδ, CD4^+^ and CD8^+^ T cells. **(i-k)** Statistical analysis showing the frequency and total cell number of T_N_, T_E_, T_CM_, T_EM_ within **(i)** γδ, **(j)** CD4^+^ and **(k)** CD8^+^ T subsets. **(l)** Representative plots for CCR5^+^ population within γδ and CD4^+^ T_EM_. **(m)** Statistical summary of peritoneal CCR5^+^ cell number of each memory T cell compartments. Data were expressed as mean ± SEM and were analyzed by one-way ANOVA and Tukey’s multiple comparisons test, n=7-8, *p<0.05, **p<0.01, ***p<0.001.

Lineage tracing studies demonstrated that immune cells in peritoneal EM lesions originate from both eutopic endometrium and infiltrating peritoneal immune cell pool[32]. T_EM_ and T_CM_ have strong intrinsic capacity to convert to T_RM_ via acquired tissue-specific chemokine receptors[33, 34]. To determine whether T_CM_ or T_EM_ cells could be recruited to EM lesions through chemokine receptor-mediated mechanisms, we assessed the surface expression of the three chemokine receptors associated to T_RM_ trafficking and localization: CXCR3, CXCR6, and CCR5 (Supplementary Fig. 5j). TGF-β1+EF exposure resulted in a significant accumulation of peritoneal CCR5^+^ T_EM_ of γδ and CD4^+^ T cells (Fig. 4l,m). Pearson’s correlation test revealed a significant positive correlation between the frequency of peritoneal CD69^+^ T_EM_ and CCR5^+^ T_EM_ (Supplementary Fig. 5k-m), suggesting that CD69 expression and CCR5-mediated migratory capacity are linked together. To validate clinical relevance, we measured mRNA expression of CCR5 ligands *CCL3*, *CCL4*, and *CCL5* in human EM patient samples. Significantly higher transcript levels of *CCL5* were detected in the EM lesions compared to healthy normal endometrium (Supplementary Fig. 1b), providing a potential chemotactic signal for the recruitment of CCR5^+^ T_EM_ to the lesion microenvironment. Higher cell numbers of peritoneal CXCR3^+^ and CXCR6^+^ γδ T_EM_ were also observed in the TGF-β1+EF groups (Supplementary Fig. 5n,o), further demonstrating the stronger migratory capability of peritoneal γδ T cells compared to the other two conventional T cell memory subsets.

#### TGF-β1 and EF cooperatively promoted T_RM_ enrichment in EM lesions

Tissue source and disease context are known to shape the distribution, plasticity, and function of T_RM_ subsets[4, 35]. We assessed the T_RM_ distribution of γδ, CD4^+^ and CD8^+^ T cells from the uterus and lesions of EM mice without any treatment. Mouse uterus was predominantly enriched in CD69^+^ T_RM_ across all T cell subsets while mouse EM lesions exhibited an increased frequency of CD103^+^ and CD69^+^ CD103^+^ T_RM_ (Supplementary Fig. 6a-c), indicating that the emergence of CD69^+^ CD103^+^ T_RM_ within the EM lesions might reflect local immune adaptation to the EM microenvironment of T cells and the possibility that CD69^+^ CD103^+^ T_RM_ phenotype is associated with disease-specific tissue remodeling.

To understand the impact of TGF-β1 and EF on lesion architecture, we measured EM lesion weight, proliferation (Ki67), vascular density (CD31) within the EM lesion across groups and found no significant difference (Fig. 5a,b and Supplementary Fig. 6d-f). However, we observed higher mean blood vessel area and width estimation (Ferret diameter) of the vessels, the lesions from both TGF-β1 only and TGF-β1+EF groups compared to PBS and EF groups (Supplementary Fig. 6g-i). These data represent increased vasculature to the lesions, consistent with the role of TGF-β1 in supporting angiogenesis in EM[36, 37]. We then assessed the Tmem proportion within EM lesions harvested across groups. γδ T cells were more skewed towards CD44^+^ CD62L^-^ population comprising of both T_EM_ and T_RM_ compared to the other two conventional T cells, followed by CD4 T cells (Fig. 5e-f). EM lesions did not show significantly higher total T cells nor specific T cells subsets expansion (Fig. 5c). γδ T cells in the lesions polarized towards CD69^+^ CD103^+^ within the CD44^+^ CD62L^-^ population while CD4^+^ and CD8^+^ T cells did not show the same trend (Fig 5g-j), indicating preferential enrichment of CD69^+^ CD103^+^ γδ T_RM_. In EM lesions, the cell numbers of CD69^+^ CD103^+^ γδ and CD4^+^ T_RM_ in the lesions were significantly increased by the combination of TGF-β1 and EF exposure compared to the PBS, EF and TGF-β1 treated groups while CD69^+^ CD103^+^ CD8^+^ T_RM_ populations remained unchanged (Fig 5k). We did not observe significant changes in CD69^+^ T_RM_ distribution (Fig 5l). These data suggest that combined exposure to TGF-β1 and EF exposure promotes accumulation of CD69^+^ CD103^+^ γδ and CD4 T_RM_ in EM lesions.

**Fig. 5:**
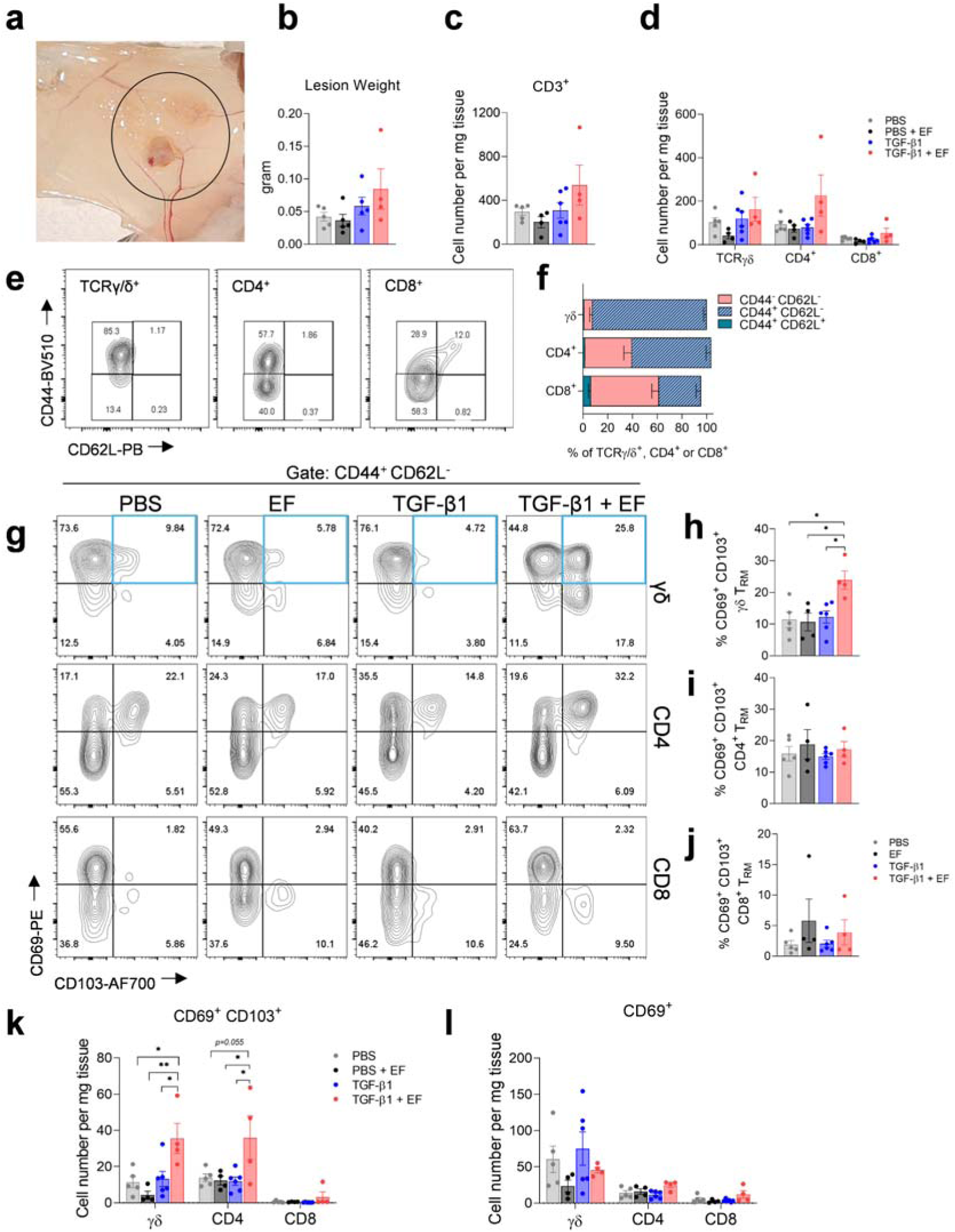
Enrichment of CD69^+^ CD103^+^ T_RM_ in EM lesions requires both sensitization with EF and TGF-β1. **(a-m)** EM induction, TGF-β1 and EF administration as detailed in figure legend 4. Flow cytometry analysis was conducted on the cells collected from digested murine EM lesions. **(a)** Image of EM lesions (in black circle) on the peritoneal wall of EM mice. **(b)** Lesion weight measured at end point. **(c)** Total CD3^+^ cell number per mg of lesion tissue. **(d)** Total γδ, CD4^+^ and CD8^+^ cell number per mg of lesion tissue. **(e)** Representative plots showing γδ, CD4^+^ and CD8^+^ T cells distribution based on CD44 and CD62L surface expression. **(f)** Bar graph showing the ratio of γδ, CD4^+^ and CD8^+^ subsets across all samples. **(g)** Representative plots showing T_RM_ populations, gated from CD44^+^ CD62L^-^ cells. **(h-j)** Statistical summary of CD69^+^ CD103^+^ T_RM_ percentage within γδ, CD4^+^ and CD8^+^ T cells. Absolute number of **(k)** CD69^+^ CD103^+^ T_RM_ and **(l)** CD69^+^ T_RM_ populations per mg lesion tissue. Each data point on the bar graphs represents pooled cells isolated from two lesions tissues grafted in one mouse. Data were expressed as mean ± SEM and were analyzed by one-way ANOVA and Tukey’s multiple comparisons test, n=4-6, *p<0.05, **p<0.01.

### TGF-β1 and EF exposure altered transcriptional profile of EM lesions

To determine whether the EM lesions harboring higher T_RM_ abundance carry a unique transcriptional profile compared to PBS only, EF only, TGF-β1 only groups, we performed bulk RNA-seq analysis of lesions from EM mice with or without TGF and EF exposure. Principal component analysis revealed a transcriptional separation of lesions from mice injected with TGF-β1 and EF from the PBS, EF and TGF-β1 groups along PC2, which accounted for 18.08% of total variance (Fig. 6a). The combination treatment yielded 886 and 87 transcripts differentially expressed relative to their TGF-β1 and EF controls respectively, suggesting an extensive remodeling occurred within the lesion in the combination group (Fig. 6b). Pairwise transcriptomic comparison showed a selective upregulation of specific immunoglobulin variable genes (*Igkv17-121, Igkv6-13, Ighv1-54*) in the EF group compared to PBS controls (Fig. 6c,h). Concurrently, TGF-β1 suppressed expression of *Fcer2a* which encodes CD23 on mature B cells, compared to PBS baseline (Fig. 6d,h). These data suggest that while tissue factors in EF lesions support an immunoglobulin-rich B cell response, local TGF-β1 promotes the downregulation of resting B cell markers. Pairwise comparison revealed consistent upregulation of *Hif3a* gene expression (Fig. 6e,f) in TGF-β1+EF group, suggesting a hypoxia-associated alteration in EM lesions by combined TGF-β and EF signals.

**Fig. 6:**
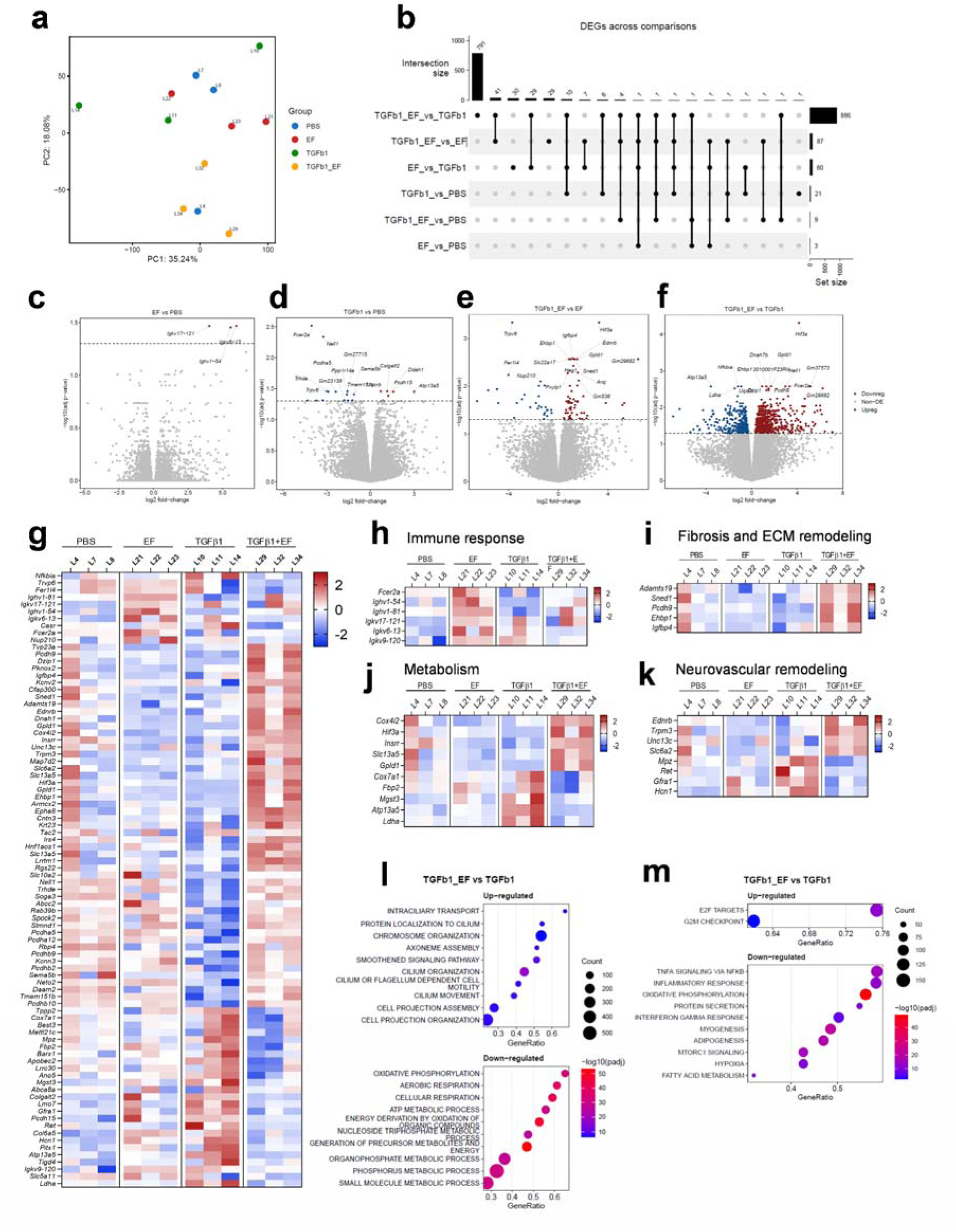
EF and TGF-β1 reprograms the transcriptional profile of EM lesions. **(a-n)** EM induction, TGF-β1 and EF administration as detailed in Fig legend 4. Bulk RNA seq was conducted on RNA samples isolated from EM lesions. **(a)** PCA plot indicating distinct transcriptomic profile of EM lesions. **(b)** UpSet plot illustrating total size and intersections of the differentially expressed genes. **(c-f)** Volcano plots (adjusted p-value < 0.05, log2FC ≥ 0.5) showing pairwise comparison between each treatment group to their appropriate control: **(c)** EF vs. PBS, **(d)** TGF-β1 vs. PBS, **(e)** TGF-β1+EF vs EF and **(f)** TGF-β1+EF vs. TGF-β1 **(g)** Supervised heatmap showing Z-score of top differentially expressed genes. **(h-k)** Heat maps showing DEGs that can be grouped into known pathways including **(h)** immune response, **(i)** fibrosis and extracellular matrix (ECM) remodeling, **(j)** metabolism and **(k)** neurovascular remodeling. **(l)** Gene ontology and **(m)** Hall mark GSEA showing upregulated and downregulated pathways between TGF-β1+EF vs. TGF-β1 groups.

Hierarchical clustering of the top differentially expressed genes confirmed that the combined TGF-β1+EF lesions exhibited the most pronounced gene expression divergence among all conditions (Fig. 6g). To further characterize the functional pathways altered across experimental conditions, we profiled selected DEGs spanning immune response, extracellular matrix dynamics, metabolic regulation, and neurovascular remodeling. Notably, the TGF-β1+EF group exhibited heightened ECM and fibrotic factor genes, including *Adamts, Sned1, Pcdh9, Ehbp1* and *Igfbp4* (Fig. 6i). Metabolic profiling revealed the induction of hypoxia and metabolic regulators, including *Hif3a, Cox4i2, Isnrr, Slc13a5* and *Gpld1* while mitochondrial genes such as *Cox7a1* and *Fbp2* were downregulated following the combined treatment of TGF-β1 and EF (Fig. 6k). Neurovascular genes displayed treatment-specific transcriptional profiles. While TGF-β1 alone induced peripheral myelin *Mpz* and neurotrophic *Ret* gene expression, the TGF-β1+ EF group upregulated endothelin *Enrb* and ion channels *Trpm3* and *Slc6a2* genes (Fig. 6l).

Gene ontology enrichment analysis comparing TGF-β1+EF and TGF-β1 alone groups showed significant enrichment of ciliogenesis and primary cilium organization, alongside a suppression of oxidative and respiration pathways (Fig. 6m). Hallmark pathway enrichment further indicated an enhanced proliferative state driven by elevated E2F targets and G2M checkpoint genes in the TGF-β1+EF group while downregulating genes involved inflammatory cascades, including TNFα signaling via NF-κB, interferon gamma response, mTORC1 signaling (Fig. 6n). Our data suggests that EM lesions with T_RM_ accumulation in TGF-β1+EF group were linked to upregulated fibrosis, hypoxia control, and cell proliferation, all of which are cardinal features associated with EM lesion survival and subsequent growth.

### γδ T cells exhibited enhanced ribosomal biogenesis and cytotoxic effector function in EM

Next, to investigate whether human γδ T cells in EM adopted tissue-resident program and unique transcriptional features in EM, we used the same public dataset GSE213216 from Fonseca et al., 2023[25]. Identifying γδ T cells population within an unsorted heterogeneous single cell RNA sequencing dataset has been known to be challenging as γδ T cells usually do not form their own cluster as they are localized within NK or CD8 T cell clusters due to overlapping effector programs and routinely detected *CD3E* and *TRDC* expression in NK cells[38, 39]. Hence, we developed a new method to identify γδ T cells by establishing a defined rule. A cell is labelled as γδ T cell when it passes all three tests on raw unique molecule identifier (UMI) counts (≥1 count for *CD3D* or *CD3G*, ≥2 counts for *TRDC* and 0 count for *TRAC*). We identified 647 γδ T cells from the dataset using the rule (Fig. 7a). We then performed clustering at low resolution (0.1) on 466 γδ T cells contributed from endometrium and EM samples without Harmony integration to avoid overcorrection and preserve biological differences (Fig. 2b). Among the three yielded clusters, EM was associated more with c0 and c1 while endometrium contributed to c2 (Fig. 7b). The distribution of γδ T cell clusters was consistent with the UMAP, with c0 and c1 clusters showing enrichment in EM compared to endometrium where c2 cluster being the predominant population (Fig. 7c).

**Fig. 7:**
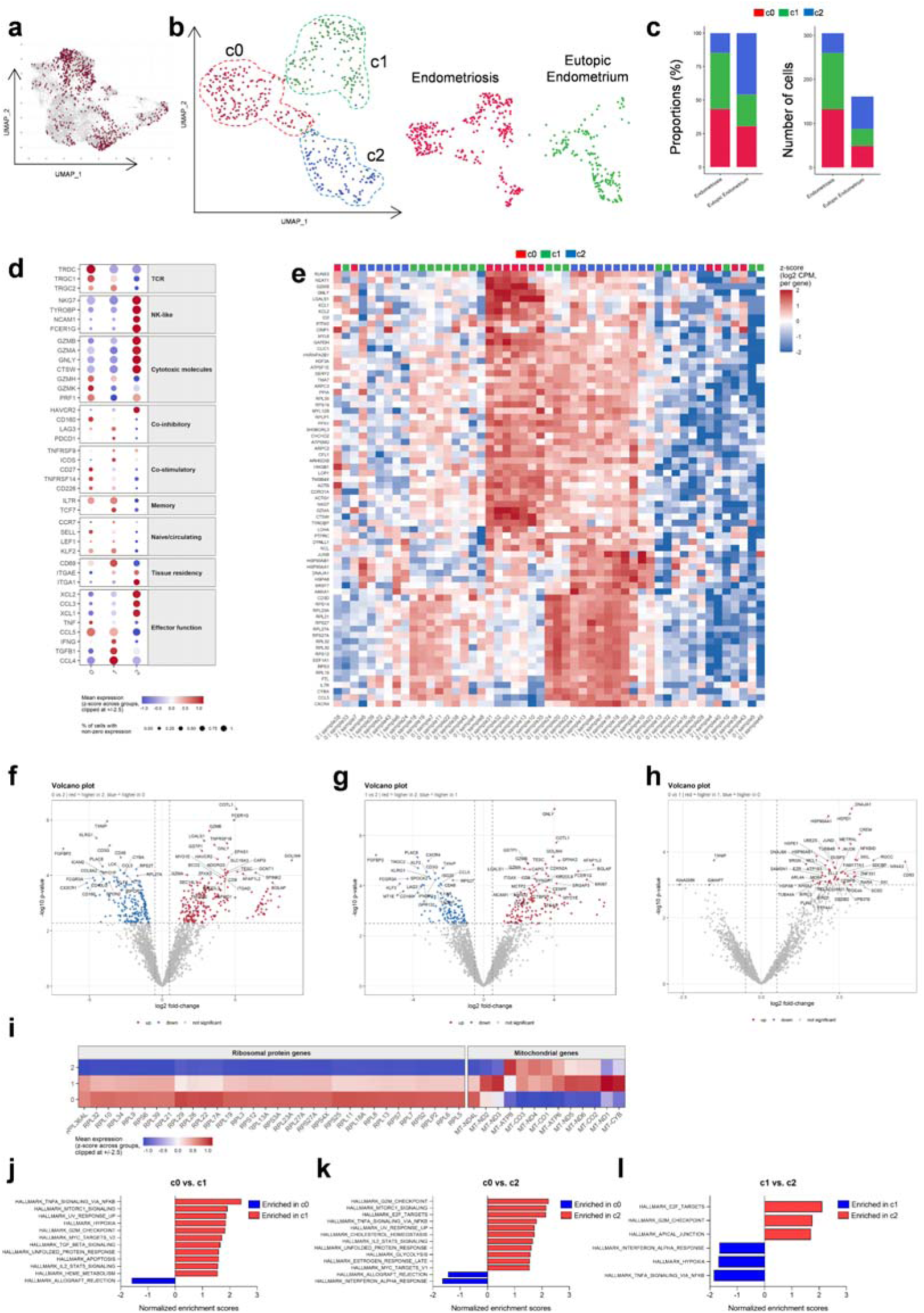
Transcriptional profile of γδ T cell subsets in eutopic endometrium and EM lesions. **(a)** UMAP showing γδ T cells (red dot). Gray dots represent non-γδ T cells **(b)** UMAP representation of three main γδ T cell clusters: c0 (red), c1 (green) and c2 (blue). **(c)** Bar graphs showing proportion (left) and number (right) of γδ clusters in EM and endometrium. **(d)** Dot plot showing the expression of selected genes to characterize three clusters. **(e)** Heatmap showing top differentially expressed genes of the three clusters across all endometrium and EM samples. **(f-h)** Volcano plot showing the pairwise comparisons of top DEGs (adjusted p-value < 0.05 and log_2_FC ≥ 0.5) between **(f)** c0 versus c2, **(g)** c1 versus 2 and **(h)** c0 versus c1. **(i)** Heatmap showing the expression of large and small ribosomal protein genes (*RPL* and *RPS*) and mitochondrial genes (*MT*). **(j-l)** Hallmark GSEA plots showing the pathway enriched in each pairwise comparison between **(j)** c0 versus c1, **(k)** c0 versus c2 and **(l)** c1 versus c2. Only enrichment pathways having adjusted p < 0.05 were included in the plots.

The expression profiles of genes associated with gamma delta chains, function, lymph node homing and tissue residency revealed the identity of the three clusters (Fig. 7d). c2 contained tissue-resident NK-like cytotoxic γδ T cells upregulating canonical NK cell-associated genes (*NKG7, TYROBP, NCAM1, FCERG1*). These cells upregulated transcripts of cytotoxic molecules (*GZMA, GZMB, GNLY, CTSW)*, immune attractants (*XCL1, XCL2, CCL3)* and tissue resident markers (*ITGAE*, *ITGA1)* (Fig. 7d), suggesting overlapping function to resident NK cells in endometrium. c1 expressed a transcriptional profile associated with T_RM_, exhibiting T cell memory genes *IL7R* and *TCF7* as well as tissue residency markers *CD69* and *ITGAE* (Fig 7d). c1 also showed higher expression of *TGFB1* (Fig. 7d), suggesting that they might contribute to the TGF-β1-associated immune regulation in EM. c0 was the most consistent with Vγ9Vδ2 γδ T cells strongly expressing *TRGC1* (Fig. 7d). These cells also exhibited different cytotoxic and chemokine profiles compared to c2 by expressing *GZMH, GZMK* and *CCL5*. DEG analysis revealed distinct transcriptional signatures among the three clusters across endometrium and EM samples (Fig. 7e) Volcano plot of pairwise DEGs showed that c0 and c1 clusters increased expression of genes such as *FGFBP2* and *FCGR3A* while c2 was characterized by higher expression of *FCER1G* and *GSTP1* (Fig. 7f,g). c0 and c1 exhibited upregulated *CD3G* expression of the TCR complex, indicating stronger T cell identity of these two clusters. Notably, in comparison between c0 and c1, c1 exhibited a more stressed state compared to c0 as c1 induced several stress-response genes including heat shock proteins *HSP* genes while c2 upregulated *TXNIP* (Fig. 7h), a master regulator for quiescence state in naïve and memory T cells. Consistently, c0 showed the lowest mitochondrial *MT* genes expression pattern compared to the other two clusters while its ribosomal genes were upregulated (Fig. 7i). This suggests c0 cells minimize energy expenditure for long term survival while being in a metabolic priming for activation. In addition, high expression of *MT* genes in c1 and c2 revealed they were more proliferative compared to c0 (Fig. 7i). Consistently, gene set enrichment analysis (GSEA) on the pairwise DEGs validated the previous findings showing that both c1 and c2 clusters upregulated signaling pathways associated with proliferation and immune activation (Fig. 7j,k). In comparison with c1, c2 showed enhanced proliferative pathways, yet downregulated immune signaling and hypoxia pathways (Fig. 7l). Overall, while γδ T cells in endometrium exhibited their effector NK-like function, ectopic EM tissues adopted highly activated tissue-resident memory γδ T cells and a quiescent pool of γδ T cells that were prepared to meet translational demand.

### Impaired TCRγδ signaling reshaped peritoneal inflammation and T_RM_ compartment in EM lesions

To assess whether disrupting γδ T cells function affected EM-induced peritoneal environment and T_RM_ establishment, we administered TCRγδ antibody (clone: UC7-13D5) into EM mice treated with the combination of TGF-β1 and EF (Fig. 8a). This antibody has been shown to internalize TCRγδ receptor on γδ T cells while keeping the cells intact[40]. Treatment with TCRγδ antibody did not alter the total PF lavage cell number (Fig. 8b). However, peritoneal CD3^+^ T cell expansion was detected following the TCRγδ antibody administration (Fig. 8c). While γδ number was reduced due to TCRγδ internalization, CD4^+^ T cells were expanded nearly 3-fold, and CD8^+^ T cell number was not significantly altered by the antibody (Fig. 8d). When comparing cytokine profiles between γδ T cells and CD4^+^ T cells in isotype-treated controls, significantly higher proportions of γδ T cells exhibited IL-10^+^-and IL-17A^+^ while CD4^+^ T cells were significantly enriched for IFNγ^+^ production (Supplementary Fig. 7a-c). These findings highlight that γδ and CD4^+^ T cells have distinct cytokine profiles and are likely to contribute to differential immune microenvironment of EM lesions.

**Fig. 8:**
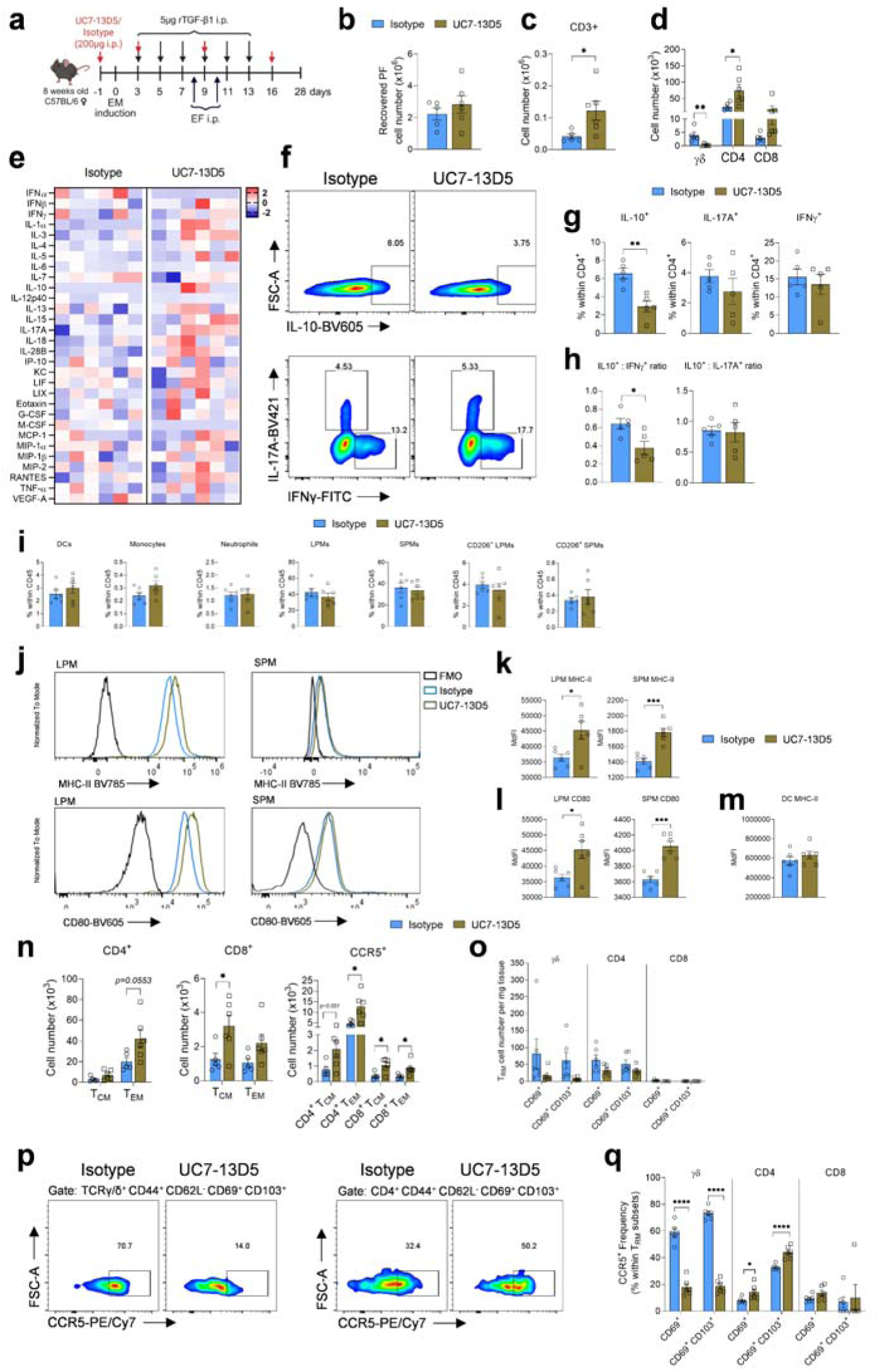
TCRγ/δ blocking alters peritoneal immune environment T_RM_ composition in EM lesions. **(a)** Experiment timeline of TCRγ/δ blocking in EM mice treated with TGF-β1 and EF. EM induction TGF-β1 and EF administration was consistent with the experiment detailed in Fig legend 4. TCRγ/δ antibody (clone: UC7-13D5) or isotype control were administered (i.p.) 24 hours before, day 3, 9 and 16 after EM induction surgery. **(b)** Total number of cells recovered from peritoneal lavage. **(c)** Total number of peritoneal CD3^+^ T cells. **(d)** Absolute number of peritoneal γδ, CD4^+^ and CD8^+^ T cells. **(e)** Heat map showing Z-scores of detected 36-plex cytokine levels (pg/mL) from peritoneal lavage. **(f)** Representative plot showing IL-10^+^, IL-17A^+^ and IFNγ^+^ CD4^+^ T cells. **(g)** Statistical analysis of IL-10^+^, IL-17A^+^ and IFNγ^+^ frequency within CD4^+^ T cells. **(h)** IL-10^+^ per IFNγ^+^ or IL-17A^+^ ratio from CD3^+^ T cell gate. **(i)** Quantification of myeloid cells including dendritic cells (DC), monocytes, neutrophils, large and small peritoneal macrophages (LPM and SPM) and their CD206^+^ subsets expressed as percentage within CD45^+^ leukocytes. **(j)** Representative histograms showing the expression of surface MHC-II and CD80 markers on LPM and SPM. **(k-m)** Quantification of median fluorescence intensity of **(k)** MHC-II and **(l)** CD80 expression of LPM and SPM and **(m)** MHC-II expression of DC**. (n)** Absolute number of CD4^+^ and CD8^+^ T_CM_ and T_EM_ and CCR5^+^ CD4^+^ and CCR5^+^ CD8^+^ T_CM_ and T_EM_ in the peritoneal lavage. **(o)** Quantification of total cell number per mg of tissue of CD69^+^ and CD69^+^ CD103^+^ T_RM_ subsets gated from γδ, CD4^+^ and CD8^+^ T cells. **(p)** Representative plot showing CCR5^+^ CD69^+^ CD103^+^ subset of γδ, and CD4^+^ T cells. **(q)** Statistical summary of CCR5^+^ population percentage within each T_RM_ subset. Data were expressed as mean ± SEM and were analyzed by unpaired two-tailed Student’s t test, n=5-6, *p<0.05, **p<0.01, ***p<0.001, ****p<0.0001.

We found that TCRγδ blocking changed the overall secretory peritoneal cytokine landscape (Fig. 8e). Notably, the proportion of IL-10-secreting CD4^+^ T cells was reduced with antibody treatment, while IL-17A^+^ and IFNγ^+^ proportions were unchanged (Fig. 8f,g). Decreased ratio between IL-10^+^ and IFNγ^+^ T cells was observed in TCRγδ antibody-treated group (Fig. 8h), suggesting that the peritoneal environment skewed toward a Th1-mediated proinflammatory state. In contrast, cytokine-producing subsets of splenic CD4^+^ T cells were unaltered following TCRγδ blockade (Supplementary Fig 7d,e). The proportion of peritoneal myeloid cells including neutrophils, dendritic cells, monocytes and macrophages were not altered by TCRγδ antibody in both peritoneum and spleen (Fig. 8i and Supplementary Fig. 8a-c). We next examined MHC-II and CD80 expression on peritoneal antigen-presenting cells (APC) (Fig. 7k) and found that large and small peritoneal macrophages exhibited increased surface MHC-II and CD80 MdFI in the antibody-treated group, consistent with an enhanced antigen-presenting phenotype (Fig. 8l). Peritoneal dendritic cells and splenic APCs remained unaltered (Fig. 8m and Supplementary Fig. 8d). We also observed an accumulation of CD4^+^ T_EM_ and CD8^+^ T_CM_ (Fig. 8n). Notably, the cell numbers of CCR5^+^ CD4^+^ and CD8^+^ T_CM_ and T_EM_ significantly increased (Fig. 8n), indicating that these cells obtained enhanced migratory capability. We also observed an increased proportion of CD4^+^ T_EM_ and CD8^+^ T_CM_ within CD4^+^ and CD8^+^ T cells in spleen while their CCR5^+^ subsets were unchanged (Supplementary Fig. 8g-i). This data further emphasizes that the accumulation of CCR5^+^ Tmem in response to TCRγδ blocking is tissue-specific for the peritoneal microenvironment in EM mice.

To further determine the role of TCRγδ signaling on the establishment of T_RM_ in EM lesions, we conducted immune phenotyping of T cells and T_RM_ populations within the EM lesions from EM mice treated with TGF-β1 and EF following the administration of TCRγδ antibody. EM lesion weight, total CD3^+^ T cells, and T cell subset density in the EM lesions were unchanged following TCRγδ blocking (Supplementary Fig. 9a-c). However, we detected the presence of TCRγδ receptor with a substantially downregulated MdFI index in EM lesions in the TCRγδ antibody-treated group (Supplementary Fig. 9d), demonstrating γδ T cells are present in lesion sites despite blocking TCRγδ signaling. We next examined whether increased CCR5^+^ peritoneal Tmem reflected T_RM_ populations in the lesions. The number of CD69^+^ and CD69^+^ CD103^+^ T_RM_ subsets within EM lesions were not significantly altered with anti-TCRγδ treatment (Fig. 8o). However, CCR5^+^ γδ T_RM_ cell proportion was significantly reduced while CD4 T_RM_ cells exhibited significantly higher proportion of CCR5^+^ phenotype following anti-TCRγδ treatment (Fig. 8p,q), demonstrating the regulatory role of TCRγδ on CCR5-expressed Tmem and orchestrating migration and anchoring of cells in inflammatory tissues including EM lesions.

## DISCUSSION

EM is a disorder where chronic inflammation and immune dysregulation shape an evolving EM lesion microenvironment, yet how these local cues establish and sustain tissue-adapted T cell immunity and memory response remains poorly understood. T_RM_ are uniquely positioned to integrate persistent antigenic and inflammatory signals with local immune responses[41], but their regulation within the peritoneal cavity and EM lesions remains largely unexplored. We identified the peritoneal microenvironment as a key determinant of T cell memory and tissue residency in EM. We show that EM lesions are enriched for T_RM_ compared with eutopic and control endometrium and, using complementary human patient samples and experimental mouse models, demonstrating that although TGF-β1 promotes an effector memory-skewed response, sustained exposure to EF is critically required for robust accumulation of CD69^+^ CD103^+^ γδ and CD4^+^ T_RM_ within EM lesions. Perturbation of γδ T cells reshaped the local immune landscape, increasing macrophage activation and CD4 T cell accumulation and trafficking while reducing IL-10 production. These findings extend the role of γδ T cells as coordinators of the local immune environment that regulates T cell memory and tissue residency in EM.

Although a few studies attempted to identify the T_RM_ populations in human endometrium and endometriotic lesions, they mostly relied on CD69 and sometimes CD103 expressions or focused specifically on CD8^+^ T_RM_[3, 16, 42–44]. Through multiplex IF staining, we identified that CD3^+^ CD69^+^ CD103^+^ T_RM_ are abundant in EM lesions of patients compared to EM-derived eutopic and non-EM control endometrium samples. Their apparent localization around a-SMA-positive areas raises the possibility that the altered structural and inflammatory milieu of EM lesions contributes to the establishment or retention of T_RM_. We also demonstrated that CD4^+^ T cells with T_RM_-associated transcriptional profile captured in human EM lesions increased in percentage within all T cells and exerted a more activated transcriptional state where they might produce factors that contribute to lesion survival compared to their endometrium counterpart. These observations prompted us to examine the local factors that govern T_RM_ differentiation and maintenance within EM lesions and to consider how lesion-derived signals may interact with the broader peritoneal memory T cell compartment. In the upper female reproductive tract (FRT) such as the endocervix and uterus, CD4^+^ T_RM_ often populate the tissues compared to their CD8 counterpart[43, 45, 46]. Additionally, γδ T cells exist in abundance in both human and mouse uterus and are involved in FRT protection[47–49]. Although the role of CD8 T_RM_ in EM lesion was highlighted in a recent EM study[16], our data suggests that unconventional γδ T cells and CD4 T cells might govern the response in EM-induced mouse model challenged with TGF-β1 by homing to the EM lesions. γδ and CD4 T cells differentiated more efficiently into CCR5^+^ T_EM_ in the peritoneum following treatment with both TGF-β1 and EF cues relative to CD8 T cells. Consistently, pronounced accumulation of CD69^+^ CD103^+^ T_RM_ was primarily observed in γδ and CD4 T cells following the combined exposure of the two factors. Overall, γδ and CD4 T_RM_ may play a pivotal role in memory response within the lesion environment.

Previous studies have demonstrated that discrete tissue microenvironments, in combination of TGF-β signaling command T_RM_ diversity, plasticity, and function, supporting the idea that T cells are preconditioned by TGF-β and subsequently imprinted for tissue-specific homing[4, 50, 51]. Here, we show that the combined exposure to TGF-β1 and EF did not simply alter T cell migratory and homing capability, it reprogrammed the transcriptional profile of the EM lesions, creating a favorable microenvironment for T_RM_. The combined treatment of TGF-β1 and EF strongly increased *Hif3a,* encoding for HIF-3α protein, which acts as a negative regulator for active hypoxia pathway[52, 53]. HIF-3α has been associated with tumor growth and worse clinical outcomes in patients across multiple cancer types including colorectal, pancreatic and breast cancer[54–57]. The upregulation of *Hif3a* in EM lesions suggests that *Hif3a* may contribute to the cellular adaptation to hypoxia and potentially influence the persistence and progression of EM lesions. Heightened TGF-β1 levels have been reported to be positively correlated with higher lactate concentrations in the PF in EM patients, similar to Warburg-like effect in cancer[58, 59]. Concurrently, single-cell transcriptomics of human EM lesions show co-activation of glycolysis and oxidative phosphorylation (OXPHOS) in ectopic lesions[60]. TGF-β1, in the context of hypoxia-reperfusion stress, promoted the expression of both anaerobic glycolysis-associated *Ldha* and OXPHOS gene *Cox7a1*, consistent with HIF-1α-driven progression in EM[61–63]. In our study, EM lesions from mice treated with combined TGF-β1 and EF adopted a different metabolic program where they upregulate *Cox4i2* and *Slc13a5*, which encode for the proteins that help optimize respiration and adapt energy production [64, 65]. Overall, combined factors suggest a highly fibrotic, prominently proliferative, metabolically organized transcriptional state and HIF-3α-regulated hypoxia in EM lesion.

Our mouse model demonstrates that γδ T cell is highly responsive to TGF-β1 and endometrial tissue cues. Despite differences between human and mouse γδ T cells in respect to proportional distribution and subtypes, particularly in female upper FRT[47, 66–68]. Using GSE213216 dataset, we showed that EM microenvironment harbors both tissue-resident memory and quiescent γδ T cells with enhanced T cell identity and ribosomal biogenesis while endometrium tissue favors NK-like γδ T cells. This data suggests that EM lesion-adapted γδ T cells are remodeled in or migrated to the EM environment and serve different functions relative to those in endometrium. We then investigated whether interference of γδ function within the EM lesion environment facilitated T_RM_ accumulation would alter the Tmem dynamics between peritoneum and the EM lesions. Using a TCRγδ antibody that induces internalization of the TCRγδ receptor while maintaining viability of γδ T cells, highlighted the requirements of TCRγδ signaling within the broader immunological landscape. Previous studies showed that γδ T cells regulate CD4 T cell function under chronic inflammation and cytokine milieu exposure[69–71]. Our data support that the blockade of TCRγδ seemingly downregulates IL-10 production in CD4 T cells and IL-10^+^ per IFNγ^+^ T cell ratio under TGF-β1 and EF exposure. This inflammatory switch likely contributes to the activation of macrophages and enhances their antigen presentation ability, which in turn produces a higher number of CD4 T_EM_ and their CCR5-positive subset as observed in our study. Consistently, we observed an induction in CCR5^+^ CD4 T_RM_ cells. This suggests that CCR5^+^ T_RM_ establishment is linked to TCRγδ signaling in γδ T cells, which also influences CCR5^+^ CD4 T_RM_ residency organization. These findings suggest that γδ T cells have a critical role in coordinating the peritoneal immune microenvironment and trafficking of memory T cells (Tmem) to inflammatory sites in response to stimuli of EM.

In summary, our study establishes that T_RM_ programming in EM is driven by the integration of TGF-β1 signaling with EF derived cues. We demonstrate that these signals act cooperatively to instruct the acquisition and maintenance of the T_RM_ state, with γδ T cells emerging as a particularly responsive population. Perturbation of this pathway alters γδ T_RM_ composition and is accompanied by changes in EM lesion transcriptomic profile, establishing a mechanistic link between the local tissue microenvironment, resident immune cell programming, and EM lesion biology. Thus, rather than representing a passive consequence of chronic inflammation, T_RM_ formation in EM is actively shaped by the unique EM lesion niche. Our findings identify the TGF-β1-EF cue axis, and γδ T cells in particular, as a key regulatory interface through which the EM microenvironment shapes local immunity and disease progression. Our data provides a previously unexplored mechanistic foundation for strategies aimed at reprogramming the immune landscape of EM lesions.

## METHODS

### Human samples

The use of human samples in this study was approved by the Queen’s University Health Sciences Research Ethics Board under the number ANAT029. Detailed clinical information of the EM patients and non-EM donors are provided in Table 1. The samples were obtained from EM patients and non-EM women with informed consent before collection. Patient samples of Cohort I, used for mIF staining, were obtained from Kingston General Hospital (Kingston, Ontario, Canada). Samples from Cohort II, used for qPCR, were obtained from Winston-Salem, NC, United States. Ectopic lesions, including ovarian and fallopian tube lesions in Cohort I were collected from EM patients undergoing total or subtotal hysterectomy. In Cohort II, the EM lesions were collected through laparoscopic surgery for lesion removal. The endometrial tissues from non-EM donors were collected by pipelle biopsy.

### Multiplex immunofluorescence

Patient information for the samples used in this experiment was provided in Table 1, Cohort I. The TMA construction was performed by the Queen’s Laboratory for Molecular Pathology at Queen’s University. The eutopic endometrium and ectopic lesion samples were matched. Two TMA slides separated by proliferative and secretory phases and assigned by pathology were made with 1 mm size core and 0.5 mm spacing between adjacent cores. For each patient or healthy control, three replicate cores from one tissue were included to represent one donor. Only cores exhibiting appropriate endometrial morphology without detachment and folding were included in the final analysis. Patients with no cores meeting these criteria were excluded from the dataset. Paraffin-embedded TMA slides were deparaffinized and rehydrated using xylene and ethanol. Antigen retrieval was performed in Tris EDTA pH 9.0 followed by citrate buffer pH 6.0 in a pressure cooker. Tween 20 (0.05%) was used to wash slides between steps. Slides were incubated in 3% bovine serum albumin to block non-specific binding, then incubated in primary antibodies including mouse anti-human CD3 (1:25, abcam, cat# ab14143), goat anti-human CD69 (1:40, R&D Systems, cat# AF2359) and rabbit anti-human CD103 (1:300, abcam, cat# ab224202) at 4°C overnight. Slides were then incubated sequentially in the following order: donkey anti-goat AF555 (1:400, Invitrogen, cat# A-21432), goat anti-mouse AF488 (1:400 abcam, cat# ab150113), goat anti-rabbit AF647 (1:400, Invitrogen, cat#A32733) and anti-human α-SMA conjugated with AF594 (1:200, Invitrogen, cat# 755-9760-82) for 1 h at room temperature (RT). Slides were counterstained with HOECHST 33258 (1:10000, abcam, cat# ab228550) for 20 min, mounted with Prolong Glass Antifade Mountant (Invitrogen, cat# P36982) and imaged on the Leica Stellaris 8 platform (Leica Microsystems). Cell segmentation, cell classification, and data analysis were performed using QuPath software v.0.7.0.

### Single-cell RNA sequencing analysis

The raw scRNAseq data were obtained from the NCBI Gene Expression Omnibus under accession number <u>GSE213216</u> published by Fonseca et al., 2023[25]. Data was analyzed using R (v4.6.1). The Seurat package (v5.6.0) and Harmony (v2.0.5) were applied to conduct unsupervised clustering analysis and remove batch effects. The normalization method was set to ‘LogNormalize’. We analyzed 101,217 cells named “T/NK cells” cluster by the original paper. The cluster was confirmed to contain T cells due to the high TCR complex (*CD3D, CD3E, CD3G)* gene expression. After clustering the T/NK cells using Seurat and Harmony integration with default resolution (0.8), NK cell clusters with low transcript levels of TCR complex genes were removed from the analysis. When clustering for all T cells, high resolution (1.2) and Harmony integration was used. For γδ t cells, we used low resolution (0.1) without integration to avoid overcorrection. Raw counts from the RNA counts layer were summed per cell group and replicate to make pseudobulk libraries. In edgeR, low-expressed genes were removed with filterByExpr (min.count = 10) and libraries were TMM-normalized with calcNormFactors. A two-group design (∼group, no covariates) was fitted with glmQLFit, and differential expression was tested with the quasi-likelihood F-test (glmQLFTest), with p-values adjusted by Benjamini-Hochberg. GSEA analyses were conducted using fgsea package and plotted on GraphPad PRISM v8.0. We only included Hallmark signaling pathways with adjusted p-value < 0.05.

### Quantitative RT-PCR

Total RNA from the samples of patient Cohort II were extracted from homogenized tissues using Total RNA Purification Kit (Norgen, cat#17200) and reverse-transcribed to cDNA using RT^2^ First Strand Kit (Qiagen, cat# 330401) following the manufacturer’s instructions. Real time PCR was conducted using the RT^2^ SyBr Green qPCR Mastermix (Qiagen, cat#330502) and run on Lightcycler 480 PCR System (Roche Diagnostics). Relative mRNA levels were normalized to the expression level of *GAPDH* mRNA. Patient information was provided in Table 1, Cohort II. The human primers used in this study were listed in Table 2.

### Mice

Female C57BL/6 mice from Charles River Laboratories (Wilmington, MA) and housed under 12-hour dark/light cycle, *ad libitum*. Syngeneic EM induction was performed on 8-week-old mice after 1 week of acclimatization to Queen’s Animal Care Facility. All procedures were approved by the Queen’s Institutional Animal Care Committee (Animal Protocol 2025-2629).

### Endometriosis induction

Our EM-induced mouse model was described in previous studies[72]. Briefly, to prepare for uterine biopsies, the surrounding fat was removed from the uterus. Uterine horns from donor mice were cut longitudinally and placed in a sterile petri dish in which their endometrium layer was placed facing upward. 4mm biopsy punch (Integra Miltex, Princeton, USA) was used to obtain uterine biopsies. Two uterine biopsies were surgically grafted onto each recipient’s peritoneal wall using VetBond^TM^ Tissue Adhesive (3M, cat#1469SB) The abdomen was then sutured and closed with staples. Sham surgery followed the same procedure as EM induction without uterine biopsies being grafted.

### In vivo treatments

For the EF i.p. injection, the donor-to-recipient mouse ratio for EF injection was 1:4. The fragments were collected by scraping the endometrial lining of donor mice using a size-10 scalpel blade on a petri dish and were finely minced in PBS until they fit into 25-G needles. 200 μl of PBS containing EF was injected intraperitoneally (i.p). into EM mice as per experiment. For TGF-β1 treatment, 5µg of murine recombinant TGF-β1 (Biolegend, cat#763104) was administered i.p. into naïve or EM mice every other day for a total of six doses, starting from day 3 or 4 after the EM-induction surgery depending on the recovery condition of the mice. Anti-mouse TCRγδ antibody (Bio X Cell, cat# BE0070) or its isotype (Bio X Cell, cat# BE0091) were injected i.p. 24 hours before EM induction surgery, on day 3, 9, and 16 after EM induction. TCRγδ antibody or isotype administration was synchronized with TGF-β1 treatment to minimize additional handling of the animals.

### Single cell suspension isolation

At end point, peritoneal fluid, spleen and lesion samples were collected for tissue processing. Peritoneal immune cells were isolated by injecting 5 mL cold PBS into mouse’s peritoneal cavity, massaging the inflated peritoneum to dislodge attached cells, and aspirating the peritoneal lavage. The spleen was mechanically disassociated through a 70 µm nylon cell strainer (VWR, cat#76327-100). Red blood cells in splenocyte suspension were removed using Ammonium-Chloride-Potassium Lysing buffer (Gibco, cat# A1049201) for 5 min at RT as per manufacturers instruction. To isolate immune cells from the EM lesion, lesion tissues from each mouse were enzymatically digested in digestion buffer containing Hank’s Balanced Salt Solution without Mg^2+^/Ca^2+^ (Gibco, cat#14175095), 1 mg/ml Collagenase I (Sigma-Aldrich, cat#C1-28), 0.5 mg/ml Collagenase II (Sigma-Aldrich, cat#C2-28), 0.5 mg/ml Collagenase IV (Sigma-Aldrich, cat#C4-28) and 80 µg/ml DNase I (Roche, cat#10104159001) for 90 minutes at 37°C. After incubation, the enzymatic activity was stopped by adding ice cold RPMI-1640 (Gibco, cat#11875093) supplemented with 10% FBS (Corning, cat#35-016-CV), and the digested tissues were mechanically digested through a 70 µm cell strainer. The cells were pelleted, resuspended with 35% Percoll (Cytiva, cat#17089102) and centrifuged at 940 xg for 10 min, slow acceleration and deceleration to isolate viable immune cells. CD3^+^ T cells from lesion were further enriched by EasySep Mouse T Cell Isolation Kit (STEMCELL Technologies, cat#19851) following manufacturer’s instructions.

### Flow cytometry

Surface staining was performed for 30 min, at 4°C in Gibco PBS (Gibco, cat# 10010023) supplemented with 2% FBS. Single cell suspension was pre-incubated with anti-mouse CD16/32 (Biolegend, cat#101320) for 10 min at 4°C prior to surface staining with fluorescent-conjugated antibodies mixture. To assess cytokine production, 1×10^6^ cells were incubated with phorbol 12-myristate 13-acetate (PMA) (81nM), ionomycin (1.33µM) and Brefeldin A (5μg/ml) using Cell Activation Cocktail (Biolegend, cat# 423304) for 6 hours at 37°C, 5% CO_2._ After activation, cells were stained with extracellular antibodies and fixed using Intracellular fixation buffer (Invitrogen, cat# 00-8222-49) for 30 min at 4°C. For intracellular staining, the activated cells were washed and incubated with antibodies in 1X Permeabilization buffer (Invitrogen, cat# 00-8333-56) for 30 min at RT. Dead cells were excluded by using Zombie Green (Biolegend, cat#423112) or Zombie Aqua (Biolegend, cat#423102) Fixable Viability Kit. The information about the antibodies used for flow cytometry staining was detailed in Table 3. Fluorescently labeled cells were acquired by CytoFLEX S (Beckman Coulter) and data were analyzed by using FlowJo v10.7.2.

### Peritoneal cytokine measurement

500uL of peritoneal lavage was collected and centrifuged at 400xg for 5 minutes. Supernatant was used to assess inflammatory cytokines and chemokines concentration. Thirty-six markers were measured in the samples using Luminex® 200™ system technology and the Eve Technologies’ Mouse Cytokine/Chemokine 36-Plex Discovery Assay® Array (MD36) as per the manufacturer’s instructions for use (MILLIPLEX® Mouse Cytokine/Chemokine Magnetic Bead Panel (cat#MCYT1-190K, MilliporeSigma, Burlington, Massachusetts, USA). The 36-plex consisted of Eotaxin/CCL11, G-CSF, GM-CSF, IFNα, IFNβ, IFNγ, IL-1α, IL-1β, IL-2, IL-3, IL-4, IL-5, IL-6, IL-7, IL-9, IL-10, IL-12p40, IL-12p70, IL-13, IL-15, IL-17A, IL-18, IL-28B/IFNλ3, IP-10/CXCL10, KC/GROα/CXCL1, LIF, LIX/CXCL5, MCP-1/CCL2, M-CSF, MIG/CXCL9, MIP-1α/CCL3, MIP-1β/CCL4, MIP-2/CXCL2, RANTES/CCL5, TNFα, and VEGF-A. Assay sensitivities of these markers range from 0.13 – 43.62 pg/mL.

### Murine EM lesion histology

Murine EM lesion samples were fixed in 4% PFA overnight and stored in 70% ethanol prior to tissue processing. Tissues were embedded in paraffin and sectioned into 4μm thickness. Slides were stained with anti-CD31 antibody (New England Biolabs, cat# 77699S) at 1:300 dilution and Ki67 (abcam, cat# ab15580) at 1:2000 dilution after antigen retrieval in citrate buffer pH6.0 for 20 min and EDTA buffer pH9.0 for 20 min. The staining was detected using BOND Polymer Refine detection kit (Leica Biosystems, cat# DS9800) and the Leica Bond RX automated slide stainer (Leica Biosystems). Slides were scanned using Olympus VS120 Scanner. CD31 and Ki67 staining were analyzed using HALO AI Software (Indica Labs). For the quantification of the number, area and Ferret diameter of blood vessels within EM lesions based on CD31 staining, three random high-power fields were selected from one lesion section of each mouse. The field was selected based on predefined morphological criteria. The regions containing glandular lumina or empty spaces were excluded from the analysis, and only intact stromal region was quantified. Blood vessel number, mean area, and Feret diameter were assessed using ImageJ.

### Bulk RNA sequencing

Total RNA was isolated from snap-frozen mouse lesion tissues using Total RNA Purification Plus Kit (Norgen Biotek, cat# 48300). Bulk RNA sequencing was performed by McGill Genome Centre (MGC, Quebec, Canada) on the NovaSeqX Plus 1.5B (Illumina). Sequencing data was analyzed by Bioinformatics services of MGC. In summary, adaptor sequences and low-quality score bases (Phred score < 30) were first trimmed using Trimmomatic[73]. The resulting reads were aligned to the GRCm38 assembly of the Mus musculus reference genome, using STAR[74]. Read counts were obtained using HTSeq[75] with parameters -m intersection-nonempty - stranded=reverse. For all downstream analyses, we excluded lowly expressed genes with an average read count lower than 10 across all samples. Raw counts were normalized using edgeR’s TMM algorithm[76] and were then transformed to log2-counts per million (log2CPM) using the voom function implemented in the limma R package[77]. To assess differences in gene expression levels, we fitted a linear model using the lmfit function (method = "robust"). Nominal p-values were corrected for multiple testing using the Benjamini-Hochberg method. Gene set enrichment analysis based on pre-ranked gene list by t-statistic was performed using the R package fgsea (http://bioconductor.org/packages/fgsea/).

### Statistical analysis

All the data in this study were presented as mean ± standard error mean and were analyzed by GraphPad Prism v8.0 software (San Diego, CA). For comparisons between two groups or multiple comparisons between groups, unpaired two-tailed t test or one-way ANOVA was used, respectively to determine the significance of differences. Statistical significance was represented as *p<0.05, **p<0.01, ***p<0.0001, ****p<0.00001. For the analysis of the relationship between CD3^+^ CD69^+^ CD103^+^ T_RM_ cells and α-SMA^+^ area, non-parametric Spearman correlation test was used to ensure a rigorous analysis against clustering data points near the origin. Pearson’s correlation analysis was performed to assess the relationship between CCR5^+^ T_EM_ and CD69^+^ T_EM_ frequency among live lymphocytes in the same cohort of mice under similar experimental conditions.

## DATA AVAILABILITY

The publicly available scRNAseq dataset used in this study can be obtained from GEO (GSE213216). Raw sequencing data of bulk RNAseq on mouse lesions has been deposited on the NCBI BioProject database (BioProject ID: PRJNA1534532) and is publicly available as of the date of publication.

## CONTRIBUTIONS

D.H.N.V. led the study design, experiments, analysis and wrote the paper. C.T. conceptualized and supervised the study. K.R., P.A.D.L and A.W. aided in experimentation. K.B.Z, M.S., T.C. B.A.L constructed TMA and provided human samples. K.S. and M.A. aided in data analysis. All authors read, revised and approved the final version of the paper.

## SUPPLEMENTARY FIGURES

**Supplementary Fig. 1:**
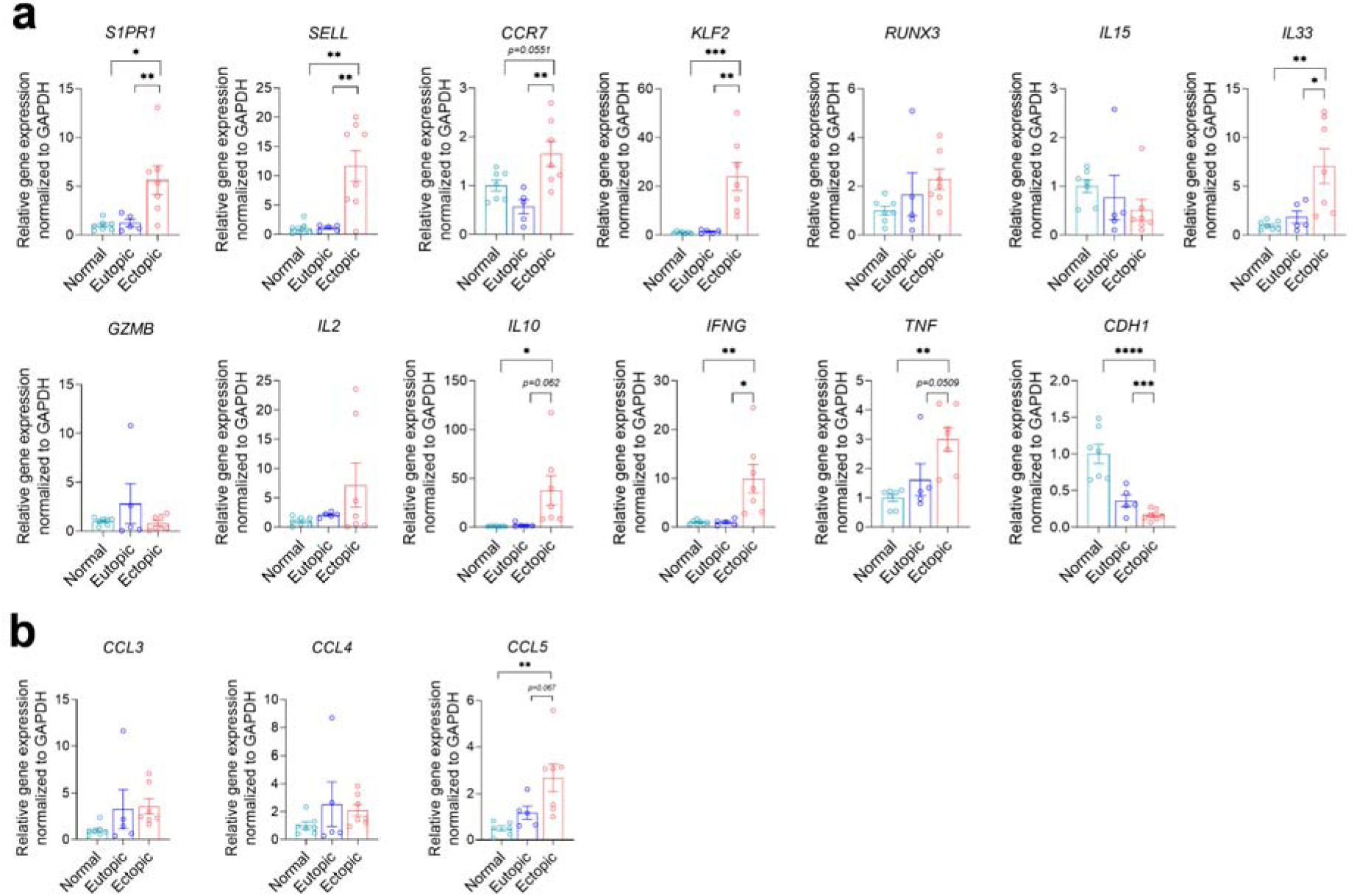
Expression levels of T_RM_-associated genes of human EM lesions and endometrial tissues. **(a)** Statistical analysis of T_RM_-associated genes, including tissue exit markers (*S1PR1, SELL, CCR7, KLF2*), T_RM_ conical molecular drivers (*RUNX3, IL15, IL33*), effector molecules (*GZMB, IL2, IL10, IFNG, TNF*) and E-Cadherin (*CDH1*) in ectopic lesions (n=7) and eutopic endometrium (n=5) from EM patients and normal endometrium (n=7) from non-EM donors **(b)** qPCR expression of CCR5 ligands, including *CCL3*, *CCL4*, and *CCL5*. Data were expressed as mean ± SEM and were analyzed by one-way ANOVA with Tukey’s multiple comparisons test, n=5-7, *p<0.05, **p<0.01, ***p<0.001, ****p<0.0001.

**Supplementary Fig. 2:**
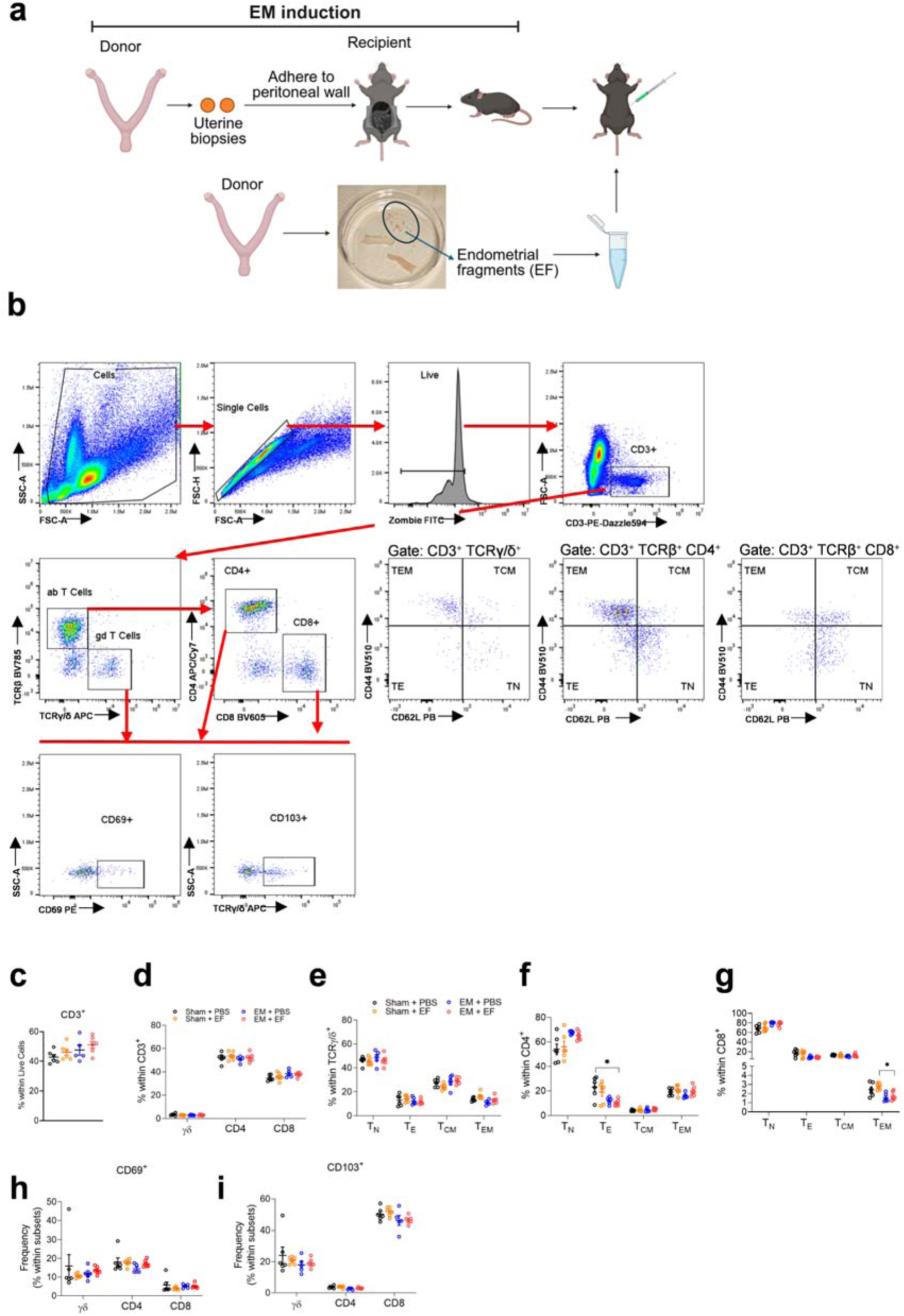
Immune cells profile of EM-mice rechallenged with EF. **(a)** Diagram summarizing the EF rechallenge model (see “Method”). Donor mice were pooled to collect EF. The ratio between donor mice and recipient mice for the rechallenge was 1:4. **(b)** Gating strategy used to identify memory, naïve and effector subsets within γδ, CD4^+^ and CD8^+^ T cells in the peritoneum: CD44^hi^ CD62L^-^ (T_EM_), CD44^hi^ CD62L^+^ (T_CM_), CD44^lo^ CD62L^-^ (effector T cells T_E_) and CD44^lo^ CD62L^+^ (naïve T cells T_N_). CD69^+^ and CD103^+^ populations were gated from γδ, CD4^+^ and CD8^+^ T cells to investigate the activation of each T cell subset **(c-i)** Statistical summary of T cells composition in spleen collected from the mice in Fig. 2. **(c)** Percentage of CD3^+^ T cells within all live splenocytes. **(d)** Percentage of γδ T cells, CD4^+^ and CD8^+^ T cells within CD3^+^ T cells. **(e-g)** Percentage of T_EM_, T_CM_, T_E_ and T_N_ within spleen **(e)** γδ, **(f)** CD4^+^ and **(g)** CD8^+^ T cells. **(h,i)** Percentage of **(h)** CD69^+^ and **(i)** CD103^+^ subpopulations within each T cell subset. Data were expressed as mean ± SEM and were analyzed by one-way ANOVA with Tukey’s multiple comparisons test, n=6, *p<0.05.

**Supplementary Fig. 3.**
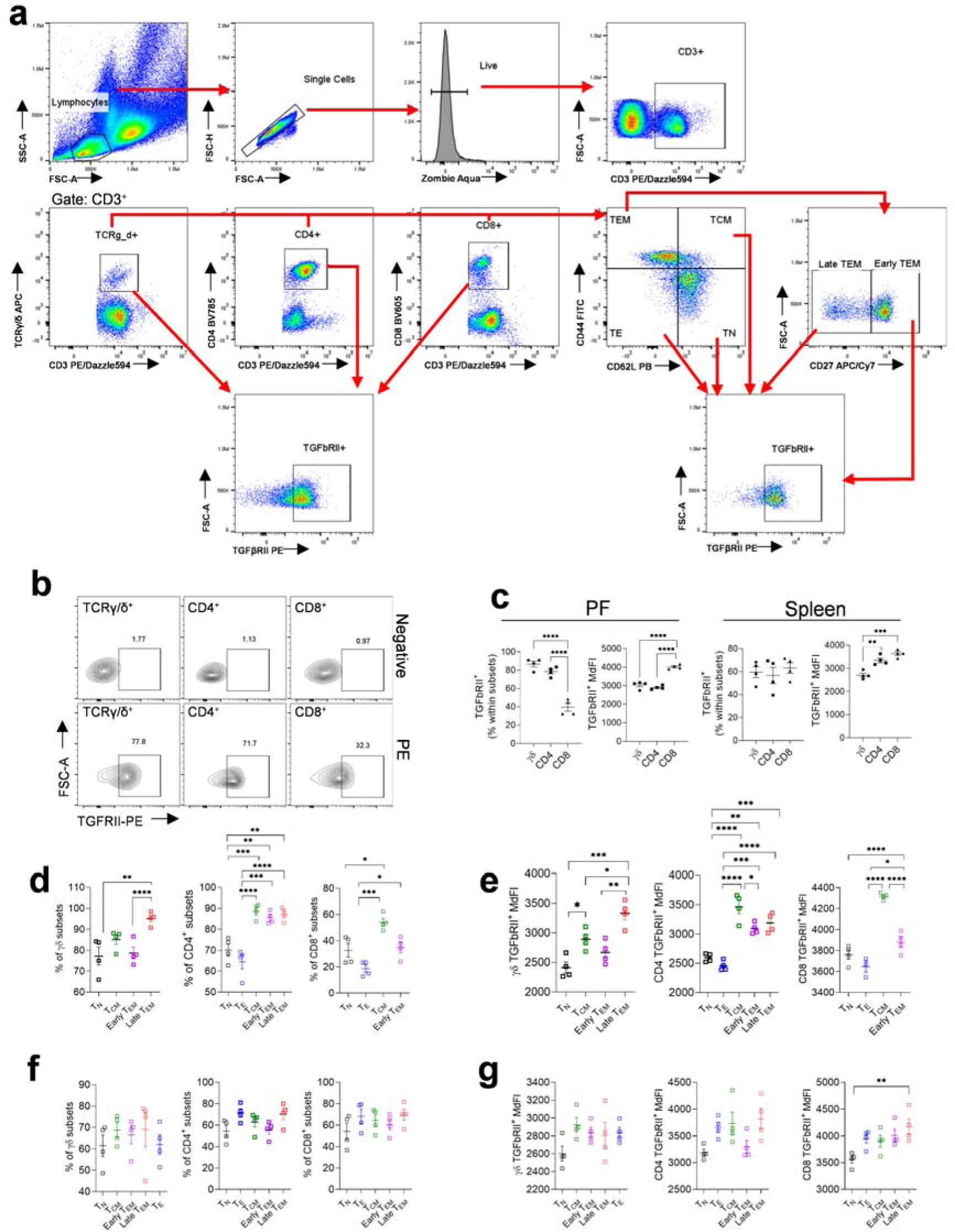
Comparison between TGFβRII expression on peritoneal and spleen T cells. **(a-b)** Analysis of TGFβRII expression on peritoneal T-cell subsets of eight weeks old female naïve mice. **(a)** Gating strategy used to identify the expression of TGFβRII on the surface of T cell subpopulations. TGFβRII expression gated from main T cell subsets (TCRγ/δ^+^, CD4^+^, CD8^+^) and their effector T_E_, naïve T_N_ and memory T cells including central memory T cells T_CM_, early effector memory T cells T_EM_ and late T_EM_. CD27 marker was used to differentiate between early (CD27^+^) and late (CD27^-^) T_EM_. **(b)** Representative plots showing the gating for TGFβRII expression on T cell subsets. Upper panels showing fluorescence minus one (FMO) controls for PE used to define TGFβRII gate for each T cell subset. **(c)** Quantification of TGFβRII^+^ frequency within γδ, CD4^+^ and CD8^+^ T cells and median fluorescence intensity of the TGFβRII^+^ population. **(d)** Percentage of TGFβRII^+^ population within subsets of peritoneal γδ, CD4^+^ and CD8^+^ T cells. **(e)** Median fluorescence intensity of TGFβRII^+^ populations of peritoneal T cell subsets. Peritoneal CD44^lo^ CD62L^-^ (T_E_) γδ T cells and CD44^hi^ CD62L^-^ CD27^-^ (late T_EM_) CD8^+^ T cells were excluded from the statistical summary due to low cell numbers. **(f)** Percentage of TGFβRII^+^ population within subsets of spleen γδ, CD4 and CD8 T cells. **(g)** Median fluorescence intensity of TGFβRII^+^ populations of spleen T cell subsets. Data were expressed as mean ± SEM and were analyzed by one-way ANOVA with Tukey’s multiple comparisons test, n=4 *p<0.05, **p<0.01, ***p<0.001, ****p<0.0001.

**Supplementary Fig 4:**
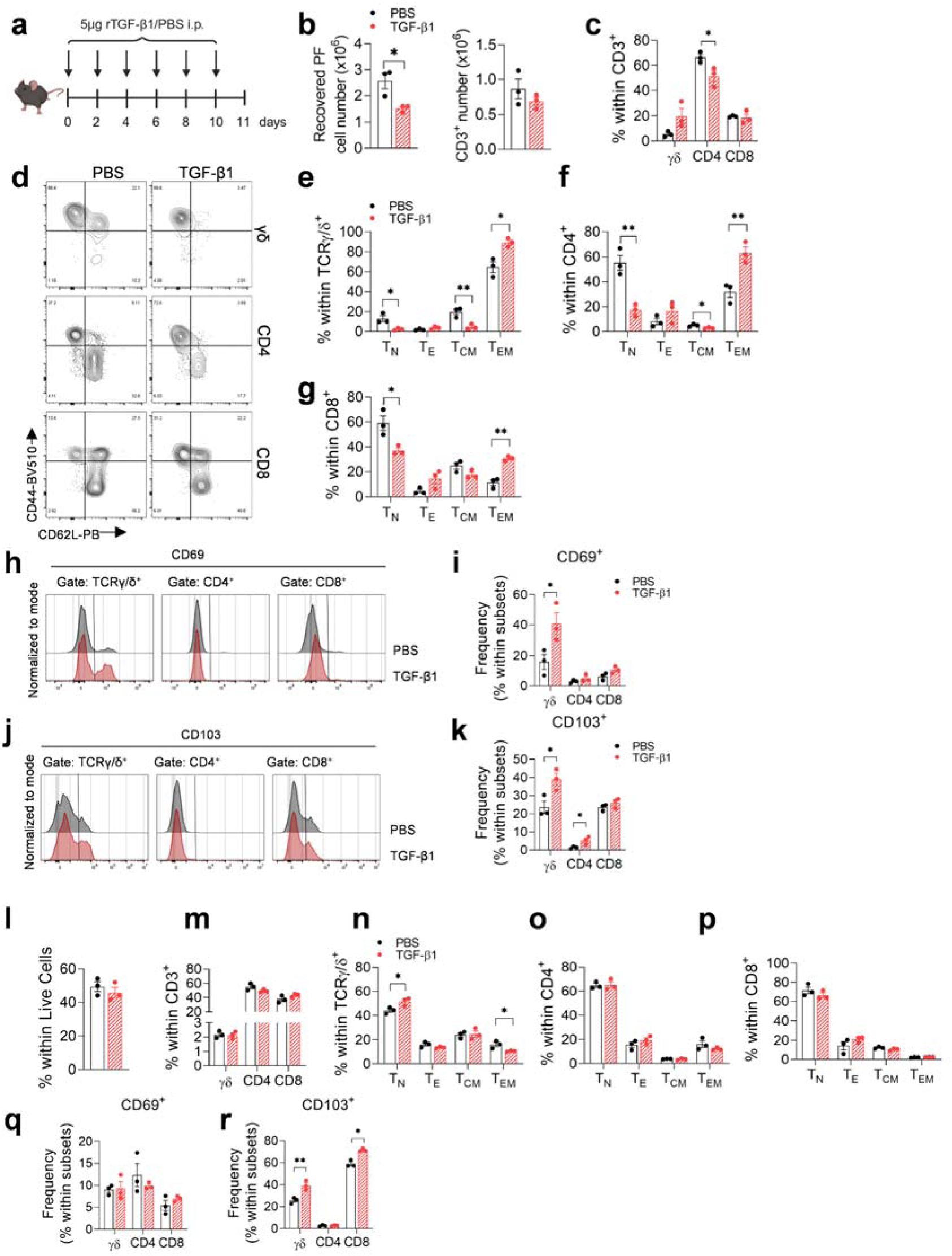
TGF-β1 shapes peritoneal Tmem pool by promoting T_EM_ phenotype. **(a-r)** Eight weeks old female C57BL/6 mice received i.p. injections of 100µL of PBS or recombinant TGF-β1 (rTGF-β1: 5µg/mice) once every two days for a total of 6 injections. **(a)** Schematic diagram. **(b)** Total number of cells and total number of peritoneal CD3^+^ T cells recovered from peritoneal lavage. **(c)** Frequency of γδ, CD4^+^ and CD8^+^ T cells within CD3^+^ population. **(d)** Representative gates of T_N_, T_E_, T_CM_, T_EM_ and subpopulations within γδ, CD4^+^ and CD8^+^ T cells. **(e-g)** Statistical analysis γδ T_N_, T_E_, T_CM_, T_EM_ frequency within **(e)** γδ T cell, **(f)** CD4^+^ and **(g)** CD8^+^ T cell populations. **(h)** Histogram representing CD69 expression and **(i)** Statistical summary showing the percentage of CD69^+^ population within γδ T cell, CD4^+^ and CD8^+^ T cells. **(j)** Histogram representing CD103 and **(k)** statistical summary of CD103^+^ within γδ T cell, CD4^+^ and CD8^+^ T cells. **(l-r)** Statistical summary of spleen T cell composition of splenocytes collected from mice in Fig. 3. **(l)** Percentage of CD3^+^ T cells within total live splenocytes. **(m)** Percentage of γδ, CD4^+^, CD8^+^ T cells within CD3^+^ T cells. **(n-p)** Percentage of T_EM_, T_CM_, T_E_ and T_N_ within **(n)** γδ, **(o)** CD4 and **(p)** CD8 T cells. Percentage of **(q)** CD69^+^ and **(r)** CD103^+^ subpopulations within each T cell subset. Data were expressed as mean ± SEM and were analyzed by unpaired two-tailed Student’s t test, n=3. *p<0.05, **p<0.01.

**Supplementary Fig. 5.**
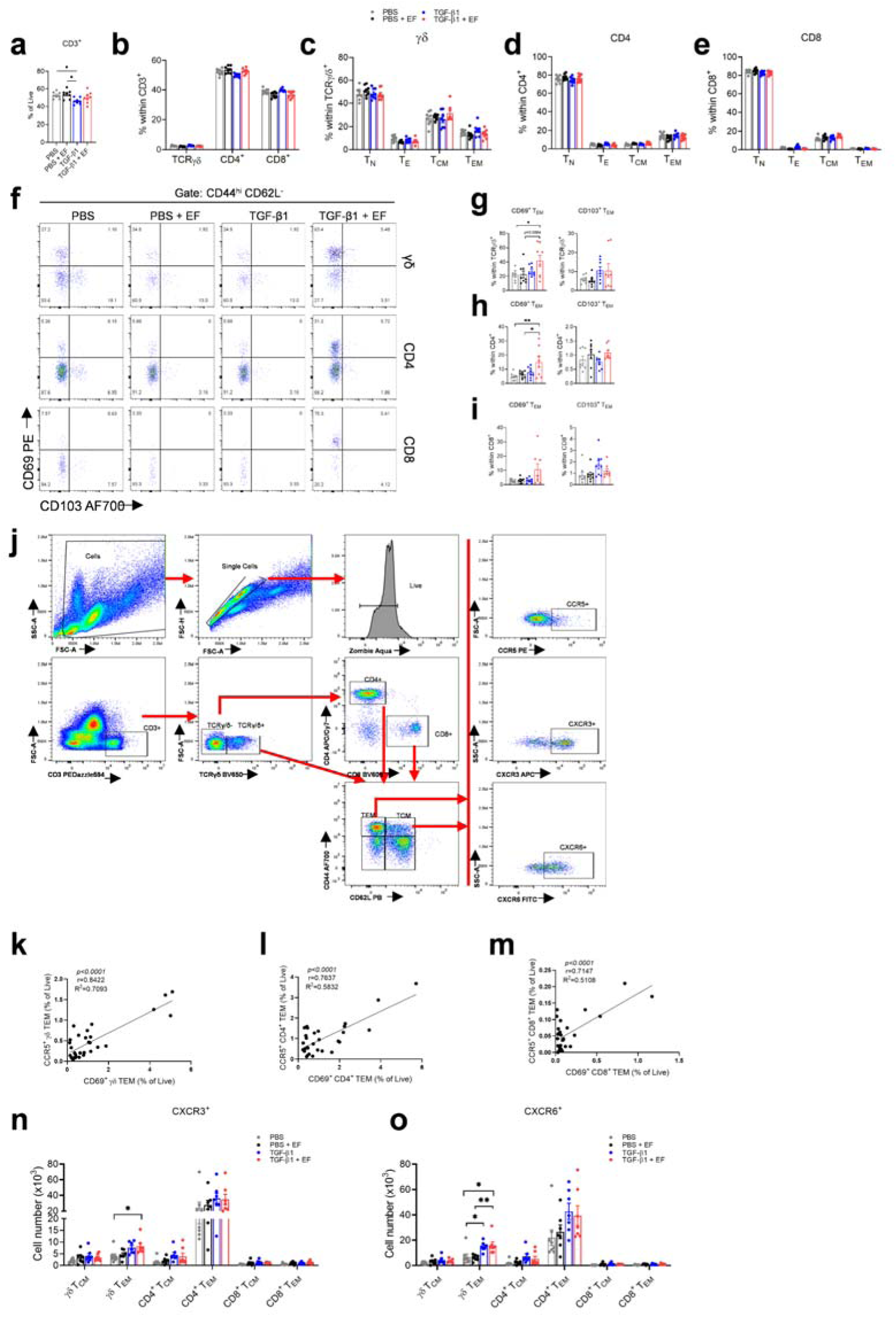
Effects of TGF-β1 and EF exposure on spleen and peritoneal T cells. **(a-o)** EM induction, TGF-β1, endometrial fragment administration and TCRγ/δ antibody administration as detailed in Fig legend 4. **(a-e)** Flow cytometric analysis of T cell composition of splenocytes collected from mice in Fig. 4a. **(a)** Percentage of CD3^+^ T cells within total live splenocytes. **(b)** Percentage of γδ, CD4^+^, CD8^+^ T cells within CD3^+^ T cells. **(c-e)** Percentage of T_EM_, T_CM_, T_E_ and T_N_ within spleen **(c)** γδ, **(d)** CD4^+^, **(e)** CD8^+^ T cells. **(f)** Flow cytometry plot and **(g-i)** statistical summary of CD69^+^ and CD103^+^ T_EM_ subpopulations within peritoneal **(g)** γδ, **(h)** CD4^+^, **(i)** CD8^+^ T cells. **(j)** Gating strategy used to determine the expression of chemokine receptors (CXCR3, CXCR6 and CCR5) on the surface of T_CM_ and T_EM_ population of γδ, CD4^+^, CD8^+^ T cells. **(k-m)** Correlation analysis between the percentage of CD69^+^ and CCR5^+^ populations within total peritoneal lymphocytes of peritoneal **(k)** γδ, **(l)** CD4^+^, **(m)** CD8^+^ T cells. Statistical test: Pearson’s correlation test. Total number of **(n)** CXCR3^+^ and **(o)** CXCR6^+^ T_CM_ and T_EM_ of γδ, CD4^+^, CD8^+^ T cells collected from the peritoneal lavage. Data were expressed as mean ± SEM and were analyzed by one-way ANOVA with Tukey’s multiple comparisons test, n=7-8. *p<0.05, **p<0.01, ***p<0.001.

**Supplementary Fig. 6.**
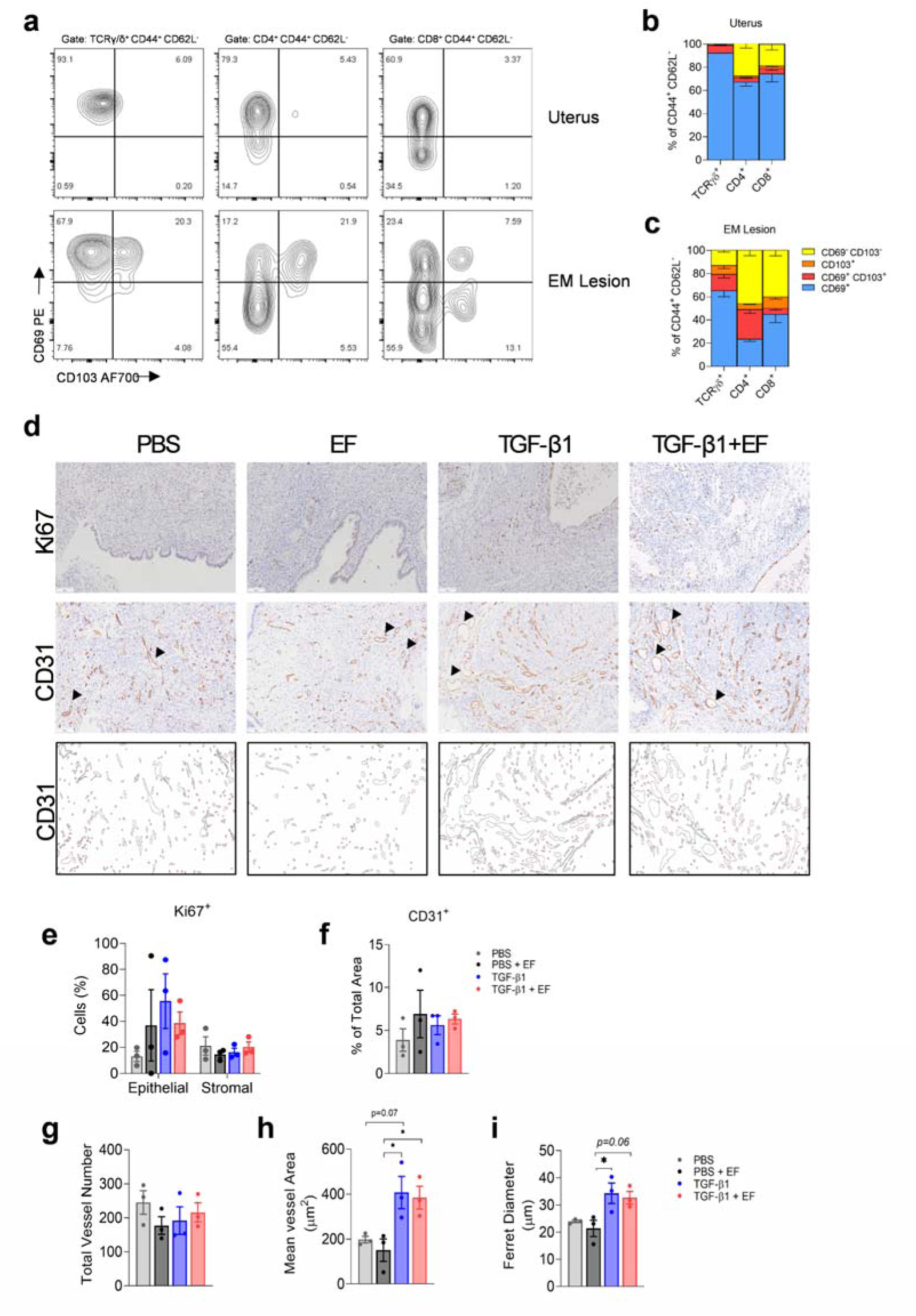
Proliferation and angiogenesis profile of EM lesions following TGF-β1 and EF exposure. **(a-c)** Phenotyping of T_RM_ composition in the uteri and EM lesions collected from EM mice (n=3) without any treatment **(a)** Representative plot of CD69 and CD103 expression among CD44^+^ CD62L^-^ T cell population in the uterus and EM lesions from EM mice. **(b,c)** Stacked bar chart showing the quantification of CD69^+^ CD103^-^, CD69^-^ CD103^+^, CD69^+^ CD103^+^ and CD69^-^ CD103^-^ proportions within CD44^+^ CD62L^-^ in the **(b)** uterus and **(c)** endometriotic lesion. **(d-i)** EM induction, TGF-β1, EF administration as detailed in Fig legend 4. **(d)** Immunohistochemistry staining for proliferation (Ki67) and vascularization (CD31) of EM lesions. Black arrows indicating the blood vessels of 4 groups (PBS, EF, TGF-β1 and TGF-β1+EF). The bottom images show the blood vessels that were calculated for number, area and Ferret diameter. **(e)** Quantification of the Ki67^+^ percentage within the total number of cells determined by hematoxylin. **(f)** The percentage of CD31^+^ area within the total lesion cross-sectional area**. (g-i)** Statistical summary of **(g)** the total number, **(h)** mean vessel area and **(i)** Ferret diameter of the CD31^+^ blood vessel structures within the high-powered fields. Each data point represents one lesion from one mouse. Data were expressed as mean ± SEM and were analyzed by one-way ANOVA with Tukey’s multiple comparisons test, n=3. *p<0.05. Scale bar = 100 µm.

**Supplementary Fig. 7.**
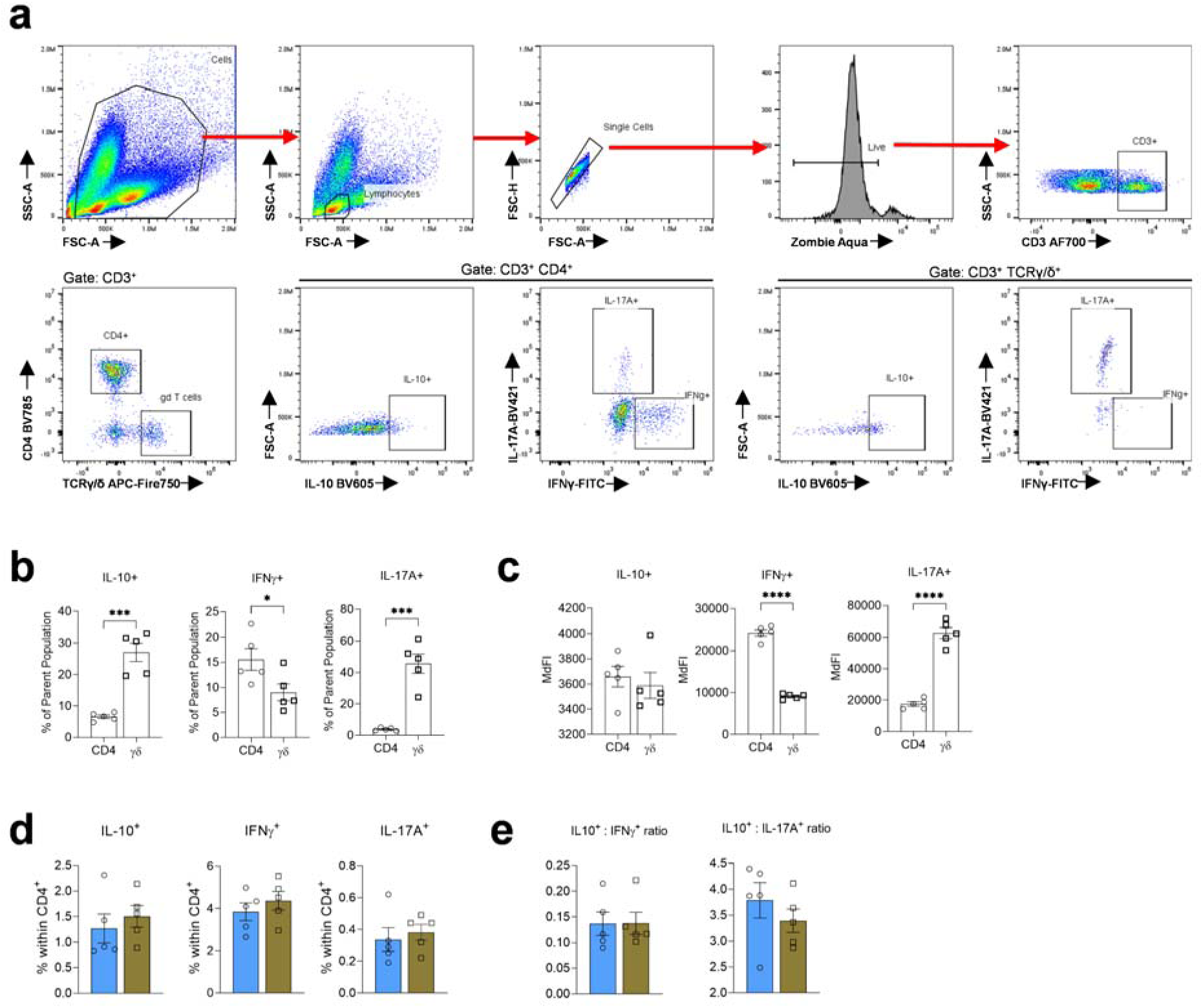
Cytokines production of γδ T cells and CD4 T cells from EM mice treated with TCRγδ antibody or isotype. **(a-e)** EM induction, TGF-β1, EF administration and TCRγ/δ antibody administration as detailed in Fig legend 8. **(a)** Gating strategy used to identify the IL-10^+^, IFNγ^+^ and IL-17A^+^ population of γδ and CD4^+^ T cells. **(b-c)** Comparison between the **(b)** percentage and **(c)** median fluorescence intensity of IL-10^+^, IFNγ^+^ and IL-17A^+^ subsets of peritoneal CD4^+^ and γδ T cells from the isotype-treated mice. **(d)** Percentage of IL-10^+^, IFNγ^+^ and IL-17A^+^ population within spleen CD4^+^ T cells in isotype vs. TCRγδ antibody group. **(e)** IL-10+ per IFNγ^+^ or IL-10+ per IL-17A^+^ ratio of spleen CD3^+^ T cells. Data were expressed as mean ± SEM and were analyzed by unpaired two-tailed Student’s t test, n=5, *p<0.05, ***p<0.001, ****p<0.0001.

**Supplementary Fig. 8.**
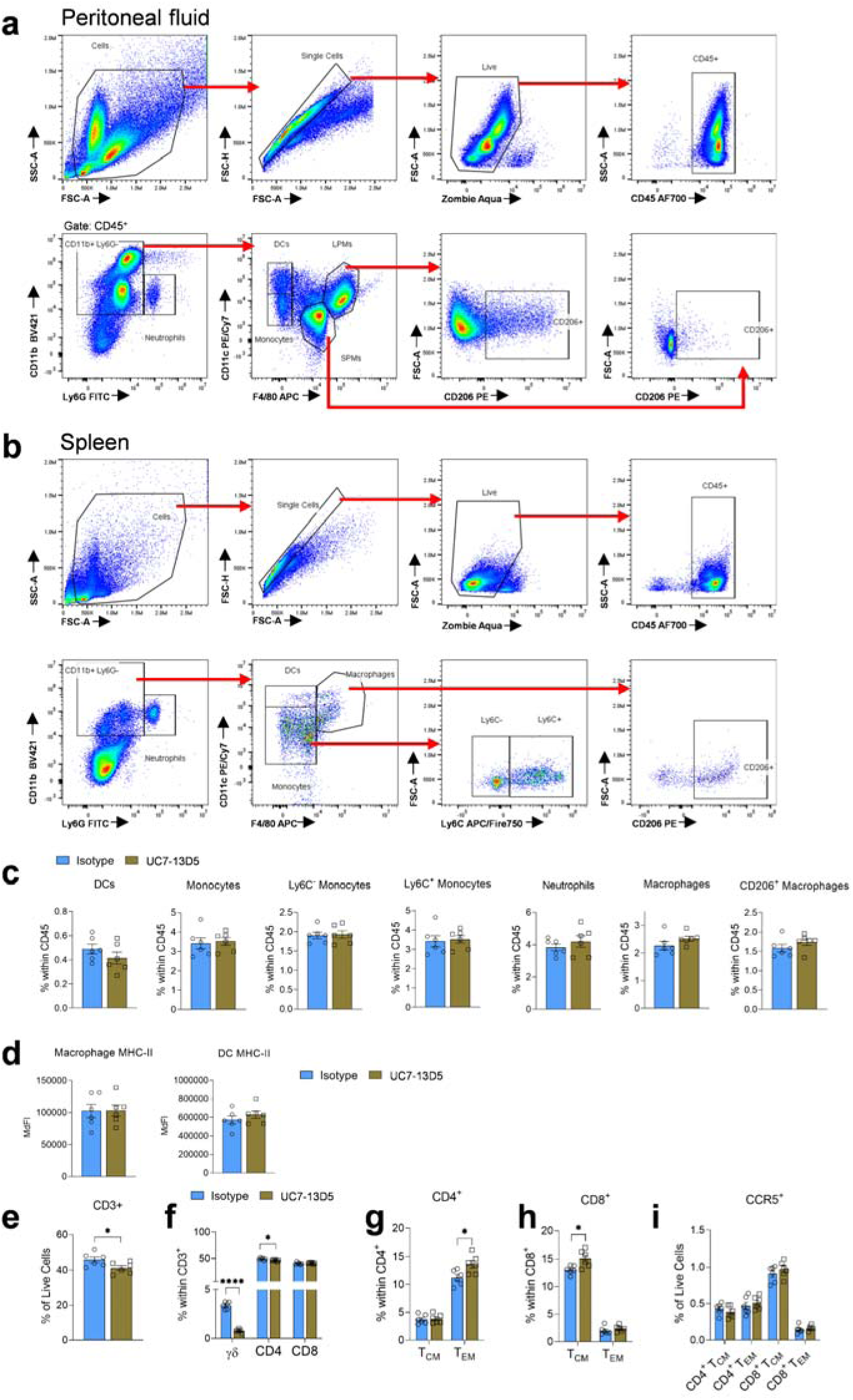
Composition of spleen myeloid cells and memory T cells following TCRγδ blocking. **(a-i)** EM induction, TGF-β1, endometrial fragment administration and TCRγ/δ antibody administration as detailed in Fig legend 8. **(a)** Gating strategy used to phenotype peritoneal myeloid cells, including neutrophils, dendritic cells (DC), monocytes, large and small peritoneal macrophages and CD206^+^ subsets of the macrophages. **(b)** Gating strategy to identify the myeloid cells in spleen, including neutrophils (CD11b^+^ Ly6G^+^), DCs (CD11b^+^ Ly6G^-^ CD11c^hi^), monocytes (CD11b^+^ Ly6G^-^ F4/80^-^ CD11c^-^) and their Ly6C^-/+^ subsets, macrophages (CD11b^+^ Ly6G^-^ F4/80^+^) and their CD206^+^ subsets. **(c)** Quantification of the proportions of the spleen myeloid cells within CD45^+^ cells. **(d)** Statistical summary of median fluorescence intensity of MHC-II on the surface of spleen macrophages and DCs. **(e)** Percentage of CD3^+^ T cells within total live splenocytes. **(f)** Percentage of γδ T cells, CD4^+^ and CD8^+^ T cells within CD3^+^ population**. (g,h)** Percentage of T_CM_ and T_EM_ of **(g)** CD4^+^ and **(h)** CD8^+^ T cells. **(i)** Statistical summary showing the proportion of CCR5^+^ T_CM_ and CCR5^+^ T_EM_ of CD4^+^ and CD8^+^ T cells within the total live splenocytes. Data were expressed as mean ± SEM and were analyzed by unpaired two-tailed Student’s t test, n=6, *p<0.05, ****p<0.0001.

**Supplementary Fig. 9:**
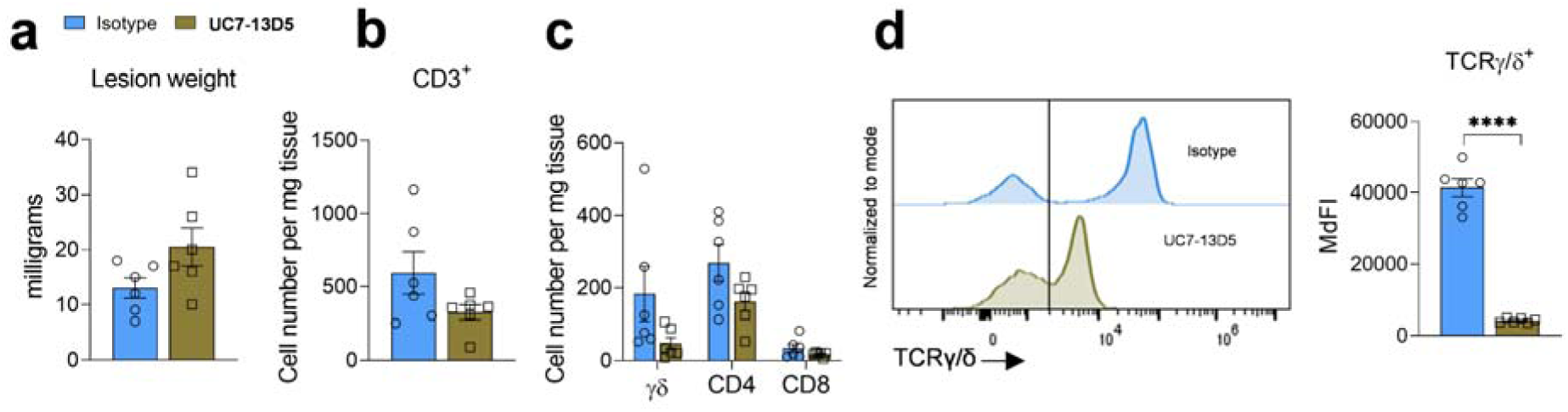
Lesion weight and T cells profile within EM lesions following TCRγδ blocking. **(a-c)** EM induction, TGF-β1, endometrial fragment administration and TCRγ/δ antibody administration as detailed in Fig legend 8. **(a)** EM lesion weight measured at end point. **(b)** Total number of CD3^+^ T cells per mg of lesion tissues. **(c)** Total number of γδ, CD4^+^ and CD8^+^ T cells per gram of lesion tissue. **(d)** Representative histogram of TCRγ/δ expression (left) and quantification of median fluorescence intensity of TCRγ/δ^+^ cells (right). Data were expressed as mean ± SEM and were analyzed by unpaired two-tailed Student’s t test, n=6, ****p<0.0001.

